# Family-Specific Protein Language Model Fine-Tuning Enables the Generation of Functional PET-Degrading Enzymes

**DOI:** 10.64898/2026.12.01.769756

**Authors:** Ömer Faruk Kolçak, Ben Ashley, İsmail Erol, Mustafa Taha Koçyiğit, İbrahim Çağrı Kurt

**Author notes:** Contributing authors.

## Abstract

The discovery and engineering of polyethylene terephthalate (PET)-degrading enzymes are constrained by the limited diversity of experimentally characterized PET hydrolases and the vast protein sequence space available for exploration. Here, we present a family-specific protein language model (PLM) framework for generating novel PET hydrolase sequences. We curate a dataset of 47,387 putative PETase-family sequences through profile hidden Markov model searches against CureCraft Atlas v1 and use these sequences to fine-tune the 151-million-parameter ProGen2-small model. A multi-stage computational filtering strategy prioritizes generated candidates for experimental characterization.

Experimental characterization identifies a sequence-distinct, computationally generated enzyme capable of hydrolyzing polymeric PET, with activity comparable to wild-type IsPETase under the tested conditions, although lower than that of established engineered PET hydrolases. These findings demonstrate the potential of family-specific generative modeling to produce functional PET-degrading enzymes beyond naturally occurring sequences. Our framework thus offers a complementary strategy for exploring PET hydrolase sequence diversity, with OpenPETase providing an experimentally validated starting point for further enzyme engineering and optimization. We make OpenPETase publicly available to promote its broad and responsible use in both academic research and commercial applications.

## 1 Introduction

The large-scale manufacture and disposal of single-use plastics is driving severe environmental degradation that threatens both ecosystem integrity and human wellbeing [1–3]. Global plastic production has outpaced any other material produced, by mass [2]. PET is the primary source of plastic production for various industries due to its highly desired properties such as cost efficiency and durability [2, 4]. However, the same properties that make PET commercially attractive also contribute to its resistance to degradation, resulting in its persistence and accumulation in the environment, including terrestrial and marine ecosystems [5, 6]. Thus, there is an urgent need for a systematic recycling pipeline that is both efficient and environmentally friendly compared to mechanical and chemical recycling.

Current PET recycling strategies include mechanical and chemical approaches, each presenting distinct advantages and limitations. Mechanical recycling offers a relatively cost-effective approach to PET waste management, although repeated processing and contamination can reduce material quality and limit recyclability [7]. Chemical recycling enables the recovery of reusable monomers and other feedstocks, but conventional depolymerization methods require substantial energy input, chemical reagents, and additional purification steps [8]. In contrast, enzymatic recycling offers a more sustainable alternative under comparatively mild reaction conditions, although limitations in reaction rates, polymer accessibility, and process efficiency remain significant challenges [9, 10]. Enzymatic PET depolymerization involves the hydrolytic cleavage of polymer ester bonds, generating soluble intermediates such as mono(2-hydroxyethyl) terephthalic acid (MHET), which can be further hydrolyzed to terephthalic acid (TPA) and ethylene glycol (EG). These products can subsequently be repolymerized into virgin-grade PET or converted into value-added chemicals [9].

Cutinases were among the first enzymes reported to catalyse the hydrolysis of PET, with early studies dating back to 2005 [11]. Since then, numerous PET-hydrolyzing enzymes have been discovered [12–14] and engineered [15–17] to improve their suitability for industrial-scale applications. A major milestone occurred in 2016 with the discovery of *Ideonella sakaiensis*, a bacterium capable of producing two complementary enzymes, IsPETase and MHETase, that enable PET depolymerization and assimilation [18]. Unlike many cutinases, which exhibit greater PET-hydrolytic activity at elevated temperatures that increase polymer-chain mobility, IsPETase demonstrates considerable activity under mild conditions. This distinctive property has motivated extensive investigations into its three-dimensional structure and catalytic mechanism [19–23], revealing structural features such as a relatively widened substrate-binding cleft that may contribute to its PET-hydrolyzing capability. Nevertheless, wild-type IsPETase exhibits limited thermal stability, restricting its applicability during prolonged reactions or at elevated temperatures that favor PET depolymerization [9]. Consequently, considerable research has focused on improving its thermostability and catalytic performance while preserving its favorable PET-hydrolyzing properties. These efforts include conventional protein-engineering approaches [24–29] and emerging machine-learning-guided design strategies [30].

To overcome the limitations in catalytic activity and thermal stability of wild-type PET hydrolases, researchers have increasingly employed computational approaches to discover naturally occurring enzymes and engineer improved variants. For example, Seo et al. mapped the evolutionary sequence landscape of the polyesterase–lipase–cutinase family using semantic networks to identify promising candidates, followed by rational engineering to develop robust variants such as Kubu-PM12, which exhibited enhanced durability and activity under demanding PET-degradation conditions [31]. Similarly, the ML-guided discovery pipeline VenusMine combined protein language models with structure-based retrieval to identify naturally occurring, thermostable, and highly active PET hydrolases, including KbPETase [32]. Building on this discovery, Wu et al. subsequently applied the PET-Flow engineering framework to KbPETase, generating VenusPETase with a 3.4-fold improvement in PET-hydrolytic activity and a 12 ^◦^C increase in melting temperature (*T_m_*) relative to its parent enzyme [33]. Taking an evolutionary approach to sequence exploration, researchers recently applied multiplexed ancestral sequence reconstruction (mASR) alongside local ancestral sequence embedding (LASE) to navigate the fitness landscape of bacterial cutinases, successfully uncovering active ancestral variants and demonstrating that PET degradation capabilities can evolve through multiple remote mutational pathways [34]. Furthermore, structure-based generative approaches utilizing inverse folding tools have been applied to redesign the thermostable PHL7 scaffold, successfully engineering variants that maintain exceptionally high PET depolymerization yields even at significantly reduced operational temperatures [35]. Expanding generative protein design to natural-language prompts, Dai et al. introduced Pinal, a 16-billion-parameter foundation model that successfully generated functional PET hydrolases [36].

Alongside sequence-based generative approaches, recent advances in computational enzyme design have enabled active-site-first strategies, in which protein scaffolds are constructed around predefined catalytic residue arrangements, often referred to as theozymes [37–39]. However, applying such strategies to PET hydrolases presents additional challenges because efficient PET depolymerization depends not only on catalytic residue geometry but also on productive interactions with an insoluble polymer surface. Although crystal structures of PET hydrolases complexed with soluble substrate analogues and hydrolysis products have provided valuable mechanistic insights [19], the binding and conformational behavior of extended PET chains remain incompletely characterized. These challenges highlight the value of complementary generative approaches that explore enzyme sequence diversity without requiring explicitly predefined catalytic geometries.

Despite these remarkable advancements—from mining existing natural diversity to exploring broad foundation models—there remains a critical need for an end-to-end generative pipeline capable of designing truly novel, high-activity PETase sequences without being constrained to pre-existing templates. To address this, we present a comprehensive machine learning pipeline for high-throughput metagenomic discovery and family-specific generative design. Our approach integrates the entire discovery lifecycle: beginning with targeted sequence search and retrieval, progressing through the fine-tuning of protein language models (PLMs), and applying rigorous structural and functional quality control (QC) filterings (Figure 1). Ultimately, this end-to-end methodology demonstrates the potential of family-specific PLM fine-tuning to generate functional PET hydrolases, as exemplified by OpenPETase (Table S1), a computationally generated enzyme that exhibited PET-depolymerization activity comparable to wild-type IsPETase under the tested conditions. By making OpenPETase publicly available, we aim to provide researchers in academia and industry with an experimentally validated starting point for further characterization, engineering, and optimization toward improved PET-depolymerizing performance.

**Fig. 1:**
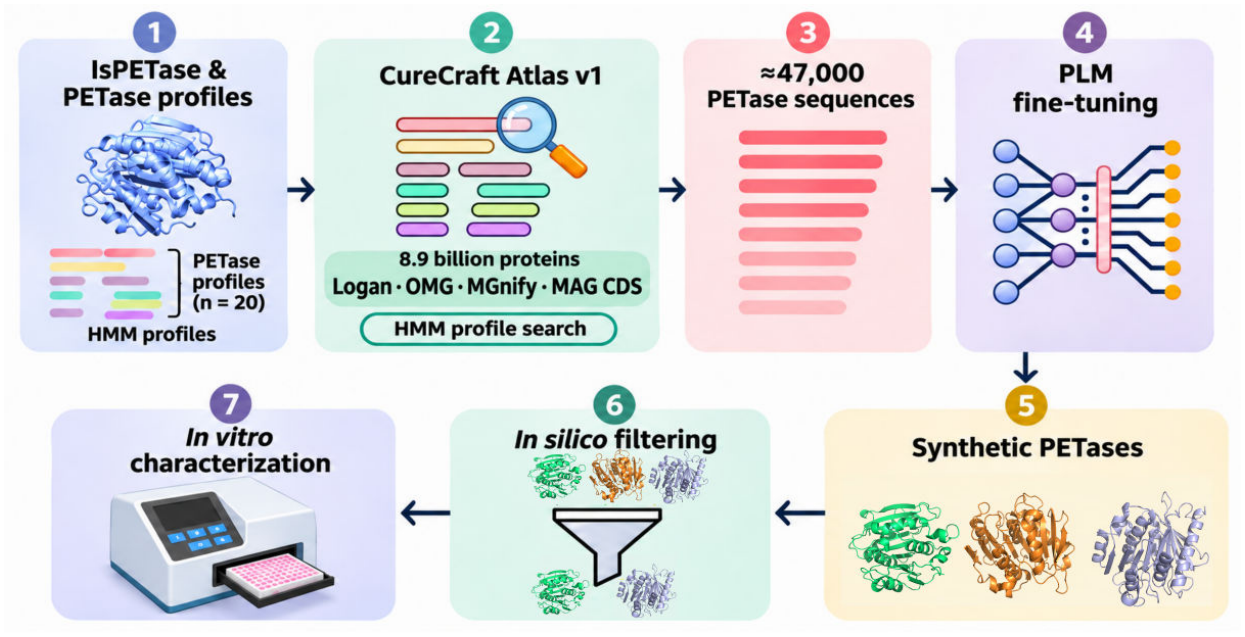
Computational pipeline for the discovery and generative design of novel PETases. The workflow begins by mining the CureCraft Atlas v1 metagenomic database using HMM profiles to establish a training cohort of natural PETase-like sequences. This dataset is used to fine-tune a protein language model, yielding a family-specific generative model (PETase-PLM). The model generates a synthetic atlas of PETase candidates, which undergo rigorous *in silico* filtering for structural confidence, sequence novelty, and physicochemical viability. This selection funnel isolates a highly enriched subset of functional candidates for downstream *in vitro* characterization.

## 2 Results

### Family-specific fine-tuning of a protein language model generates structurally robust novel PETases

To design novel PETases, we employed family-specific fine-tuning, adapting a framework similar to recent gene editor design methodologies [40]. We mined our curated database, CureCraft Atlas v1, via HMM search using high-quality hybrid HMM profiles [41, 42]. The resulting training dataset comprises 47,387 PETase-like sequences, which form 2,036 and 13,358 clusters at 50% and 90% sequence identity thresholds, respectively. A structural evaluation of a 1,000-sequence sample demonstrated high-quality predicted conformations, yielding a mean pLDDT of 0.87 and an average TM-score of 0.73 relative to IsPETase (Figure 2A,B). Furthermore, 86.7% of these sequences possess the catalytic residues requisite for PET degradation (Figure 2C). These metrics confirm that this high-quality, family-specific dataset is well-suited for fine-tuning a generative model to guide the synthesis of novel PETases.

**Fig. 2:**
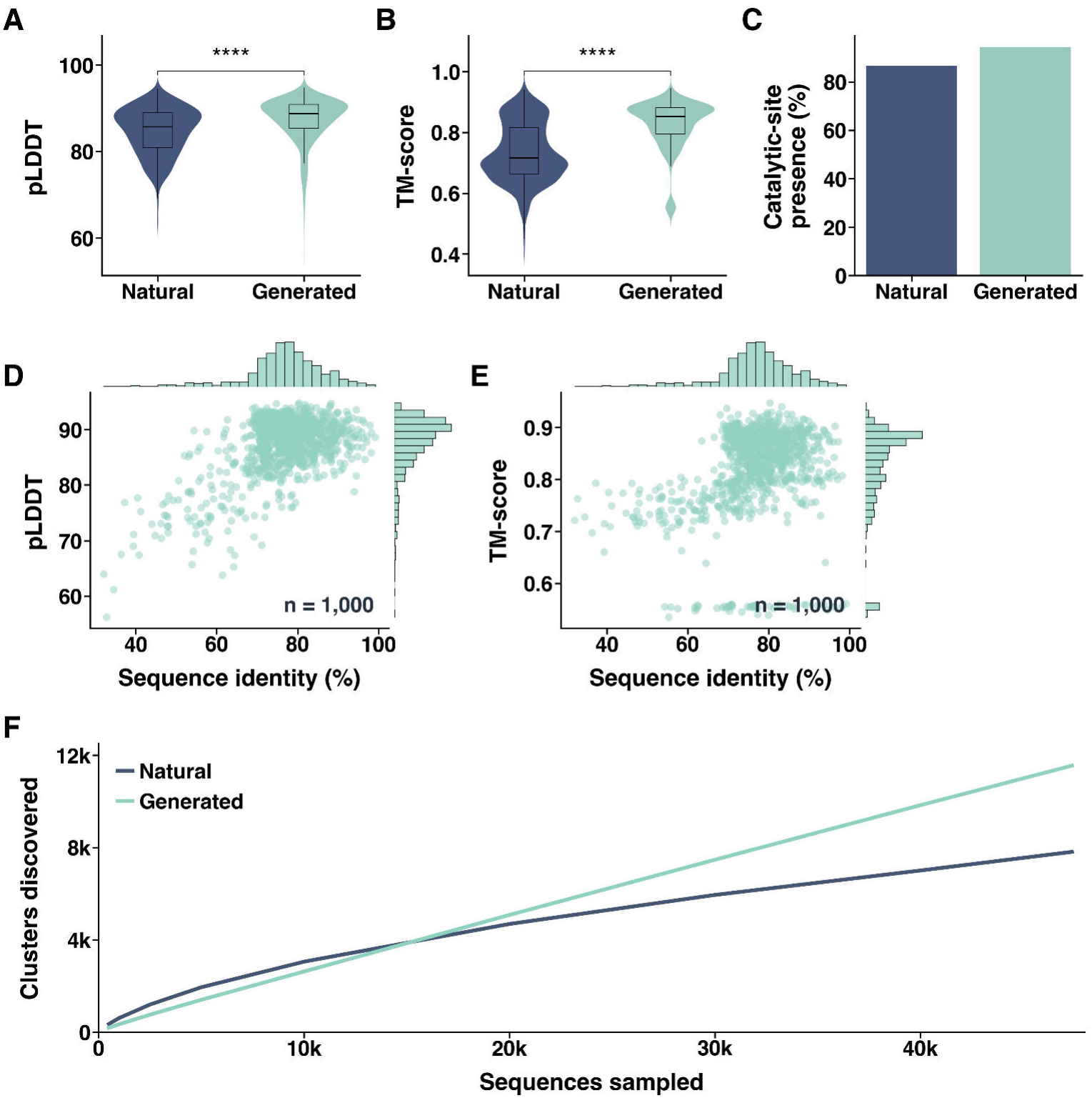
**Structural and functional evaluation of naturally sourced and generated PETase candidates. A,** Distribution of predicted local distance difference test (pLDDT) scores for natural and model-generated sequence sets. **B,** Distribution of TM-scores quantifying structural superposition against the IsPETase reference structure. Statistical comparisons between generated and natural sequences in panels A and B were performed using two-sided Mann–Whitney *U* tests (*n* = 1,000 structures per group). For pLDDT, *U* = 660,068, *P* = 2.76×10^−35^, with a rank-biserial correlation of 0.320 (95% CI, 0.272–0.367). For TM-score, *U* = 771,821, *P* = 2.29 × 10^−98^, with a rank-biserial correlation of 0.544 (95% CI, 0.500–0.586). ∗∗∗∗ *P <* 0.0001. **C,** Percentage of sequences in both datasets that possess the essential catalytic residues required for PET degradation. **D, E,** Joint distributions illustrating the relationship between sequence similarity to the natural training set and (**D**) pLDDT or (**E**) TM-score for the generated sequence candidates (n = 1000). Marginal histograms display the one-dimensional density for each respective metric. F, Collector’s curve demonstrating the number of unique clusters discovered at a 70% sequence identity threshold as a function of sampling depth. Solid lines indicate the mean, and shaded regions represent the standard deviation across independent sampling iterations.

After dataset construction, the 151-million-parameter ProGen2-small model was fine-tuned on the curated PETase-family sequences. Model performance was evaluated using perplexity across the training, validation, and out-of-distribution (OOD) datasets (Table S3). The fine-tuned model achieved perplexities of 1.27 and 1.25 on the training and validation sets, respectively, indicating comparable predictive performance across the two partitions. In contrast, perplexity increased to 1.89 on the OOD dataset, approximately 1.5-fold higher than on the validation set, suggesting reduced predictive performance on more evolutionarily divergent sequences. These results demonstrate the model’s ability to capture sequence patterns within the curated PETase family while highlighting the challenges associated with generalization beyond the training distribution.

Following fine-tuning, we sampled 250,000 candidate sequences from the family-specific ProGen2-small model (151M parameters) [43] at a temperature of 1.0 to explore the guided protein sequence landscape. Subsequent sequence-level filtering—which included the removal of non-canonical amino acids and *k*-mer repetitions, alongside

HMM and BLAST-based screening—yielded approximately 48,000 viable candidates. A collector’s curve analysis relative to the natural sequence space demonstrates that our fine-tuned PLM captures a substantially broader sequence diversity. Notably, the discovery rate has not plateaued, indicating a vast landscape available for further sampling (Figure 2F). Upon randomly sampling representatives from the 1,000 largest clusters defined at a 70% sequence identity threshold, we observed that the generated sequences exhibited superior structural metrics, including higher mean pLDDT values, elevated TM-scores, and a greater frequency of catalytic site presence (Figure 2A,B,C). We hypothesize that the generative model learns an idealized representation of the biophysical constraints underlying the PETase fold, effectively filtering out neutral evolutionary noise to produce sequences optimized for stability rather than historical phylogenetic trajectories. Furthermore, joint distribution analysis reveals a decoupling of sequence similarity from structural viability. Furthermore, joint distribution analysis revealed a relationship between sequence identity and predicted structural properties (Figure 2D,E). Although candidates with higher sequence identity generally exhibited greater structural confidence and similarity, many generated sequences maintained high pLDDT and TM-scores despite substantial sequence divergence from the natural training set. However, lower sequence identities were associated with greater variability in these structural metrics, highlighting the importance of structural evaluation when selecting sequence-distinct candidates for experimental characterization.

To select candidates for experimental characterization, we implemented a multi-stage computational filtering pipeline. Starting from the generated sequences, we first applied sequence-length constraints and excluded candidates sharing more than 75% sequence identity with any sequence in the fine-tuning dataset to prioritize sequence novelty. The remaining candidates were screened for the presence of the modified M5 motif [44], a sequence feature associated with PET-degrading enzymes. We subsequently applied physicochemical property constraints and ProteinMPNN score thresholds, following strategies previously employed to prioritize computationally designed proteins for experimental evaluation [45]. Finally, candidates were assessed using structural confidence and similarity criteria based on pLDDT and TM-score. This filtering pipeline yielded 27 candidates for subsequent experimental characterization through pNPA-based esterase screening (Fig 3A,Table S4). The 27 selected computationally generated PET hydrolase candidates were designated PETase B1 through PETase B27 and are listed in Supplementary Data 1.

**Fig. 3:**
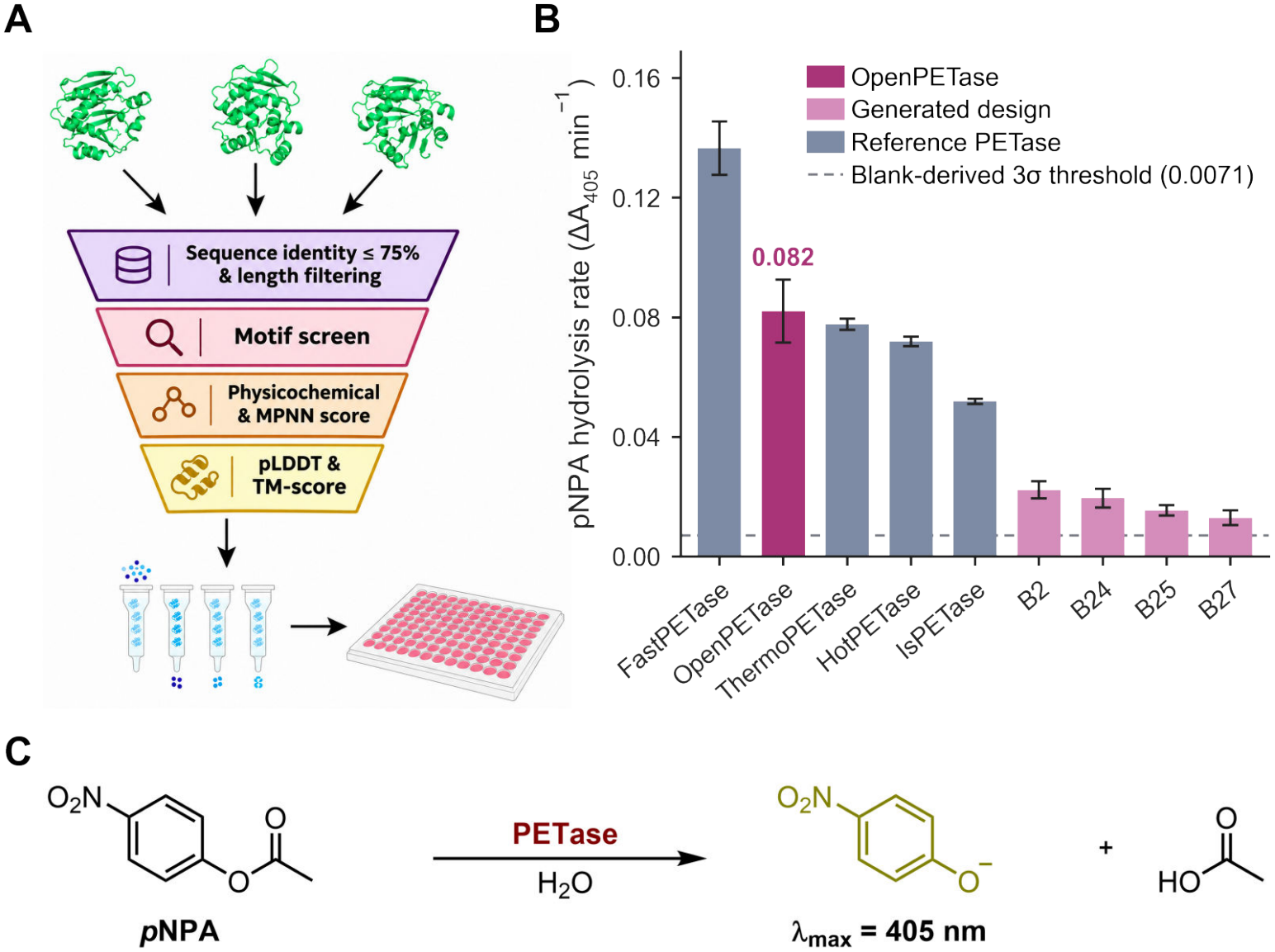
Computational selection and experimental esterase screening of PLM-generated PETase candidates. (A) Computational down-selection workflow used to prioritize generated sequences for experimental evaluation. An initial pool of generated sequences was filtered based on sequence identity, sequence length, motif preservation, physicochemical properties, ProteinMPNN-based sequence scores, and structural similarity and confidence metrics (TM-score and pLDDT), resulting in 27 candidates selected for experimental characterization. **(B)** Initial pNPA hydrolysis rates of selected generated candidates and reference PETases measured in crude *E. coli*-based cell-free expression mixtures. Bars represent mean blank-corrected hydrolysis rates (Δ*A*_405_ min^−1^), with error bars indicating standard deviations across the replicates retained after outlier screening (*n* = 3–4; see Methods). The dashed horizontal line indicates the activity threshold defined as three standard deviations (3*σ*) above the cell-free blank. OpenPETase is highlighted in dark magenta, other generated candidates in light magenta, and reference PETases in blue-gray. OpenPETase exhibited the highest mean pNPA hydrolysis rate among the generated candidates and exceeded the mean rates of IsPETase, HotPETase and ThermoPETase, although its mean ± SD range overlaps those of HotPETase and ThermoPETase; it remained below FastPETase. **(C)** Schematic representation of pNPA hydrolysis. Esterase-mediated cleavage of pNPA releases pNP and acetate. Product formation is monitored spectrophotometrically at 405 nm, where the deprotonated form of pNP exhibits strong absorbance.

### In vitro esterase screening identifies a promising functional PETase candidate

Following computational filtering, 27 PLM-generated PETase candidates were selected for experimental characterization alongside established PETase benchmarks and engineered variants reported previously [24, 27, 30]. The amino acid sequences of all experimentally characterized candidates and reference enzymes are provided in Supplementary Data 1. The N-terminal signal peptides of the selected candidates were predicted using DeepSig [46] and subsequently removed to obtain the mature protein sequences for further characterization. Proteins were expressed using an *E. coli* -based cell-free expression system at 25^◦^C for 14 h with shaking at 1000 rpm and supplementation with disulfide bond isomerase DsbC and the oxidizing agent oxidized glutathione (GSSG) to facilitate disulfide-bond formation. Soluble enzyme concentrations in the crude cell-free mixture were quantified using a split-fluorescent-tag system (Figure S1).

Substantial variation in soluble expression was observed among the generated sequences. Of the 27 PLM-generated candidates, five yielded soluble protein concentrations within the quantifiable range of the assay, whereas the remaining 22 candidates were below the lower limit of quantification (LOQ; 2.5 *µ*M). Among the generated candidates with quantifiable expression, soluble protein concentrations ranged from 2.8 to 6.8 *µ*M (99 to 227 mg/L, calculated using the molecular weight of the tagged construct).

OpenPETase exhibited a soluble enzyme concentration of 5.1 *µ*M, placing it among the highest-expressing generated candidates under the tested conditions. PETase B2 showed the highest quantified expression among the generated proteins at 6.8 *µ*M. Nevertheless, both candidates remained below several of the established PETase controls, including HotPETase (13.0 *µ*M), IsPETase (11.4 *µ*M), and ThermoPETase (22.6 *µ*M), while FastPETase exceeded the upper limit of quantification (*>* 25 *µ*M). Thus, OpenPETase displayed comparatively favorable soluble expression within the generated sequence set, although its expression yield was lower than that of the benchmark PETases in this cell-free expression system. These observations suggest that OpenPETase may be less readily expressed in soluble form than the reference PETases; however, further evaluation under alternative expression conditions is required to determine whether this reflects an intrinsic limitation of the protein.

To assess the functional activity of the generated candidates, we performed an initial colorimetric esterase screening assay using p-nitrophenyl acetate (pNPA), a soluble model ester substrate (Figure 3C). This assay enabled the identification of candidates exhibiting esterase activity; however, hydrolysis of pNPA does not necessarily indicate an ability to degrade polymeric PET, which presents additional structural and interfacial constraints. Therefore, PET-depolymerizing activity was evaluated separately using purified enzymes and solid PET substrates. For the initial screening, crude cell-free expression mixtures were assayed with 1 mM pNPA at 30°C and pH 8.0, and hydrolysis was monitored through the formation of p-nitrophenol (pNP) at 405 nm.

Among the 27 generated candidates, OpenPETase exhibited the highest initial pNPA hydrolysis rate, exceeding those of wild-type IsPETase, HotPETase and ThermoPETase under the tested conditions, although the mean ± SD ranges of OpenPETase, HotPETase and ThermoPETase overlap (Figure 3B, Fig S2). FastPETase exhibited the highest overall hydrolysis rate among the reference enzymes, approximately 1.7-fold greater than that of OpenPETase. Nevertheless, OpenPETase achieved approximately 60% of the FastPETase hydrolysis rate despite its substantially lower measured soluble expression concentration (5.1 µM versus *>*25 µM).

Following normalization for the measured soluble enzyme concentrations, OpenPETase exhibited approximately 3.5-fold higher apparent pNPA hydrolytic activity than wild-type IsPETase and 2.9-fold higher activity than HotPETase (Figure S3). The difference was also evident among generated candidates: despite its higher soluble expression concentration (6.8 µM), PETase B2 displayed approximately 4.9-fold lower apparent normalized activity than OpenPETase. For FastPETase, the soluble expression concentration exceeded the upper limit of quantification (*>*25 µM), preventing an exact normalized comparison. Nevertheless, using this concentration threshold as a lower bound indicated that the apparent activity of OpenPETase per unit of measured soluble enzyme was at least 2.9-fold higher than that of FastPETase.

These results suggest that OpenPETase exhibits higher apparent pNPA hydrolytic activity per unit of soluble enzyme than the reference PETases under the tested conditions. This finding further supports the identification of OpenPETase as a promising candidate for subsequent characterization and direct PET-depolymerization assays.

### Direct PET depolymerization assays evaluate the hydrolytic performance of the selected candidate

Given its promising esterase activity in the initial pNPA screening, OpenPETase was selected for further characterization. For thermal stability measurements, it was independently expressed in *E. coli* SHuffle T7 using a construct containing an N-terminal hexahistidine-S-tag (the tag sequence is provided in Supplementary Data 2) and subsequently purified by immobilized metal affinity chromatography (IMAC). Differential scanning fluorimetry (DSF) of the purified enzyme revealed an apparent *T_m_* of approximately 48^◦^C (Figure S4). This value is comparable to that reported for the mesophilic wild-type IsPETase [20] (∼ 46.8^◦^C), but substantially lower than those of thermostable PET hydrolases such as PHL7 [14] (∼ 79^◦^C), LCC [14] (∼ 84^◦^C), and engineered IsPETase variants including HotPETase [27] (∼ 82.5^◦^C), FastPETase [30] (∼ 67.4^◦^C), and ThermoPETase [24] (∼ 57.6^◦^C).

To evaluate whether the esterase activity observed in the preliminary pNPA screening translated into PET-depolymerizing capability, the generated candidates were further characterized using purified proteins and solid PET substrates. Reactions were performed at 37^◦^C, and the release of soluble aromatic hydrolysis products was quantified spectrophotometrically at 260 nm, with concentrations expressed as MHET equivalents (Figure 4A,D). Among the 27 generated candidates, OpenPETase was the only variant exhibiting PET hydrolysis above the activity threshold of 35 *µ*M MHET equivalents, defined as the greater of the blank-derived threshold (mean + 3 SD, 10.2 *µ*M MHET equivalents) and the calibration-based limit of quantification (Supplementary Table S5). The remaining generated candidates produced signals below this threshold, indicating that their PET-depolymerizing activity could not be reliably distinguished from background under the tested conditions. Notably, OpenPETase exhibited an endpoint product concentration comparable to that of wild-type IsPETase, demonstrating that the computationally generated enzyme retained measurable activity toward polymeric PET. A sensitivity analysis including all four technical replicates yielded similar endpoint product concentrations for OpenPETase and IsPETase (600.8 ± 114.1 and 578.5 ± 86.1 *µ*M MHET equivalents, respectively), indicating that the observed similarity in PET hydrolysis was maintained irrespective of replicate exclusion (Supplementary Table S6). This finding supports the utility of pNPA as a preliminary screening substrate, as the candidate exhibiting the highest esterase activity among the generated sequences was also the only one demonstrating detectable PET-depolymerizing activity under the tested conditions.

**Fig. 4:**
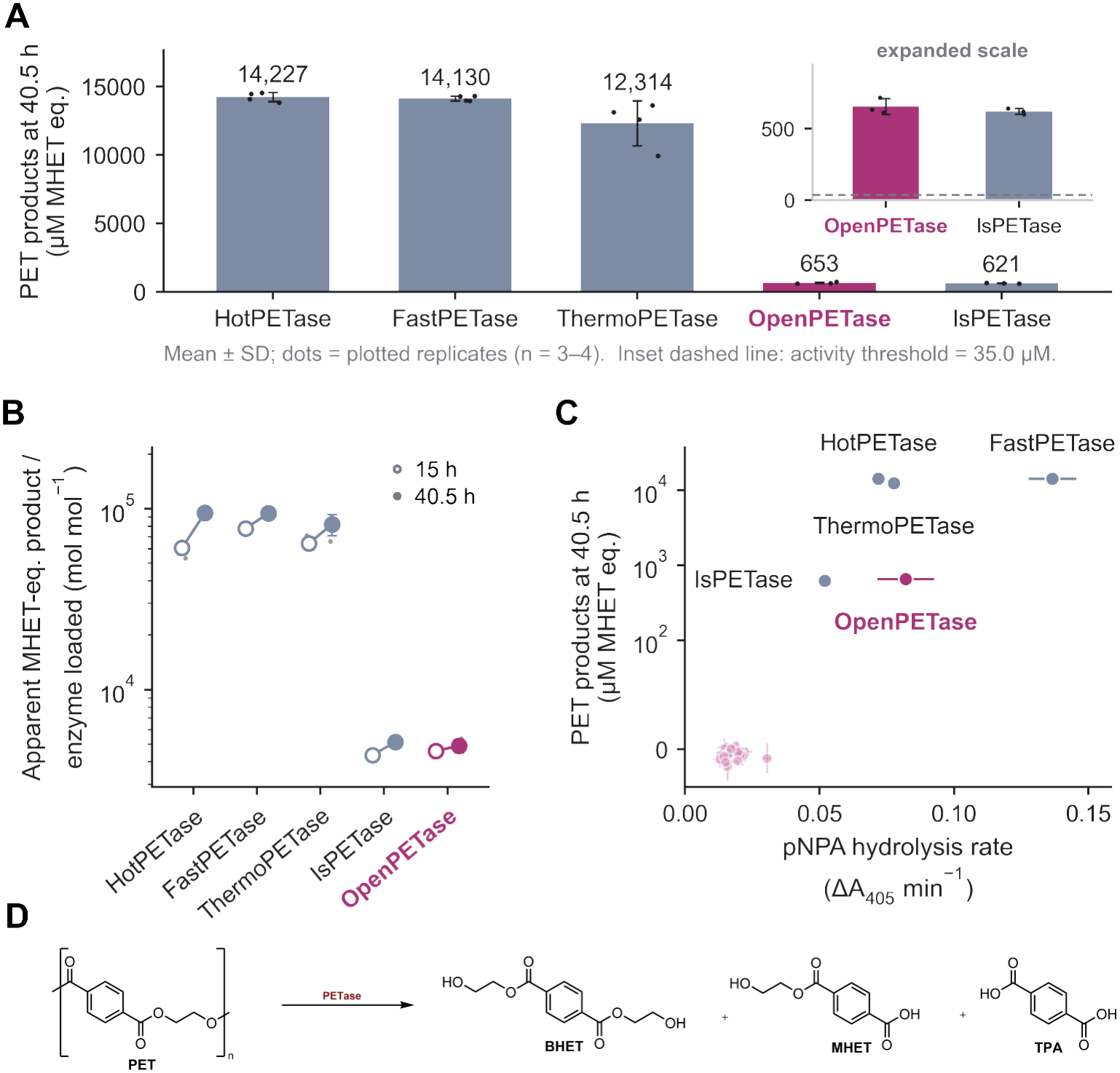
**PET-depolymerization activity of OpenPETase and reference PETases.** PET hydrolysis was evaluated using purified enzymes and solid PET substrates at 37°C. Soluble aromatic products were quantified at 260 nm and expressed as MHET equivalents. **(A)** Endpoint PET hydrolysis after 40.5 h. Bars represent means ± SD, with the individual retained replicates shown as points (*n* = 3–4; see Methods). The inset provides an expanded view of OpenPETase and IsPETase. The dashed line indicates the activity threshold, defined as the greater of the blank-derived 3*σ* value (10.2 *µ*M) and the calibration limit of quantification (35 *µ*M MHET equivalents). **(B)** Cumulative MHET-equivalent product formation normalized to enzyme loading at 15 h (open symbols) and 40.5 h (filled symbols). Connecting lines indicate changes between time points, with error bars representing SD and smaller points showing the individual retained replicates. Values represent cumulative product-to-enzyme molar ratios rather than intrinsic catalytic constants. **(C)** Comparison of initial pNPA hydrolysis rates measured in crude cell-free mixtures and endpoint PET-depolymerization products measured using purified enzymes. Points represent means ± SD in both dimensions. The shaded region indicates values below the PET assay’s calibration-based quantification limit (35 *µ*M MHET equivalents). No statistical correlation was inferred. OpenPETase is highlighted in dark magenta, with reference PETases shown in blue-gray. **(D)** Schematic representation of PET hydrolysis catalyzed by PET hydrolases, showing the chemical structures of polyethylene terephthalate (PET) and representative soluble hydrolysis products: mono(2-hydroxyethyl) terephthalate (MHET), bis(2-hydroxyethyl) terephthalate (BHET), and terephthalic acid (TPA).

Despite this promising result, OpenPETase exhibited substantially lower PET-depolymerization activity than the thermostable engineered PETase controls, including HotPETase, FastPETase, and ThermoPETase. Importantly, these experiments were conducted at 37^◦^C, below the typical bulk glass-transition temperature (*T_g_*) of PET (approximately 70–80^◦^C) [47] and the reported operating temperatures of representative thermostable PET hydrolases. Therefore, the observed differences in activity should be interpreted in the context of these relatively mild reaction conditions rather than as comparisons of the enzymes at their respective temperature optima.

Purified enzyme loading was not uniform across the assay: against a target of 150 nM, the concentrations achieved ranged from 96 to 150 nM, and only four of the 31 constructs reached the target, among them the three engineered controls HotPETase, FastPETase, and ThermoPETase. OpenPETase and wild-type IsPETase entered the reactions at 133 and 121 nM, respectively. To account for these differences, PET hydrolysis product concentrations were normalized by the corresponding enzyme loading (Figure 4B). Because this normalization divides by the measured loading, the resulting ratios are sensitive to it, and the difference in loading between OpenPETase and wild-type IsPETase is by itself sufficient to account for their relative ordering on a per-enzyme basis. Measurements at 15 h and 40.5 h showed that OpenPETase maintained a product-to-enzyme ratio comparable to that of wild-type IsPETase, whereas the engineered controls exhibited markedly greater product formation per unit of enzyme. These observations indicate that, although OpenPETase retained functional PET-depolymerizing capability, its performance remained substantially below that of established engineered PETases under the tested conditions.

Finally, we examined the relationship between hydrolytic activity toward the soluble model substrate pNPA and the degradation of polymeric PET (Figure 4C). Although OpenPETase exhibited higher apparent pNPA hydrolytic activity per unit of measured soluble enzyme than several reference PETases, this advantage did not translate into correspondingly higher PET-depolymerization activity. In particular, OpenPETase displayed PET hydrolysis comparable to wild-type IsPETase, while the engineered PETase controls achieved substantially greater PET degradation despite not consistently exhibiting higher pNPA hydrolysis rates. Furthermore, the majority of generated candidates exhibited detectable pNPA esterase activity but did not produce PET hydrolysis signals above the detection threshold. Together, these results demonstrate the value of pNPA hydrolysis as an effective first-pass screening strategy for identifying promising PET hydrolase candidates, while emphasizing the importance of direct polymer-degradation assays for evaluating their PET-depolymerizing performance.

### Ensemble PET-dimer docking and co-folding separate score blindness from induced-fit geometric competence

To characterize OpenPETase *in silico*, we reconstructed the phylogenetic framework described by Joo et al. [20] and incorporated OpenPETase into the analysis. The resulting maximum-likelihood tree placed OpenPETase within the Type I PET hydrolase lineage, clearly separated from the Type IIa and Type IIb groups containing the more *Is*PETase-like enzymes (Figure S6A). This placement was further supported by comparison of residues previously associated with catalysis and PET-substrate recognition (Figure S6B). Although OpenPETase exhibited its highest structural similarity to PHL7 and sequence similarity to BhrPETase among the reference enzymes examined (Figure S5), we selected wild-type *Is*PETase for detailed computational comparison because the two enzymes exhibited comparable mesophilic melting temperatures (∼ 48 ^◦^C vs. ∼ 46.8 ^◦^C; Figure S4) and displayed comparable PET-depolymerization activity under our 37 ^◦^C experimental conditions (Figure 4).

Consistent with its Type I phylogenetic placement, mature cysteine-free OpenPETase shares 53.1% sequence identity with Type IIb wild-type *Is*PETase (PDB: 5XJH [20]), while retaining a highly similar *α/β*-hydrolase core (Figure 5A). OpenPETase preserves the catalytic triad (S131–D176–H208) and key substrate-binding features, but contains the characteristic Type I H130/F209 motif and lacks the two disulfide bonds present in *Is*PETase (Figure S6B). In three independent apo-MD simulations per enzyme, both proteins maintained their catalytic-triad geometry, although OpenPETase sampled a broader range of active-site cleft widths. Two OpenPETase trajectories favored wider cleft conformations, whereas the third remained comparatively closed. In contrast, independently generated BioEmu [48] conformational ensembles exhibited similar semi-closed cleft geometries in both enzymes (Figure 5F; Table S7).

**Fig. 5:**
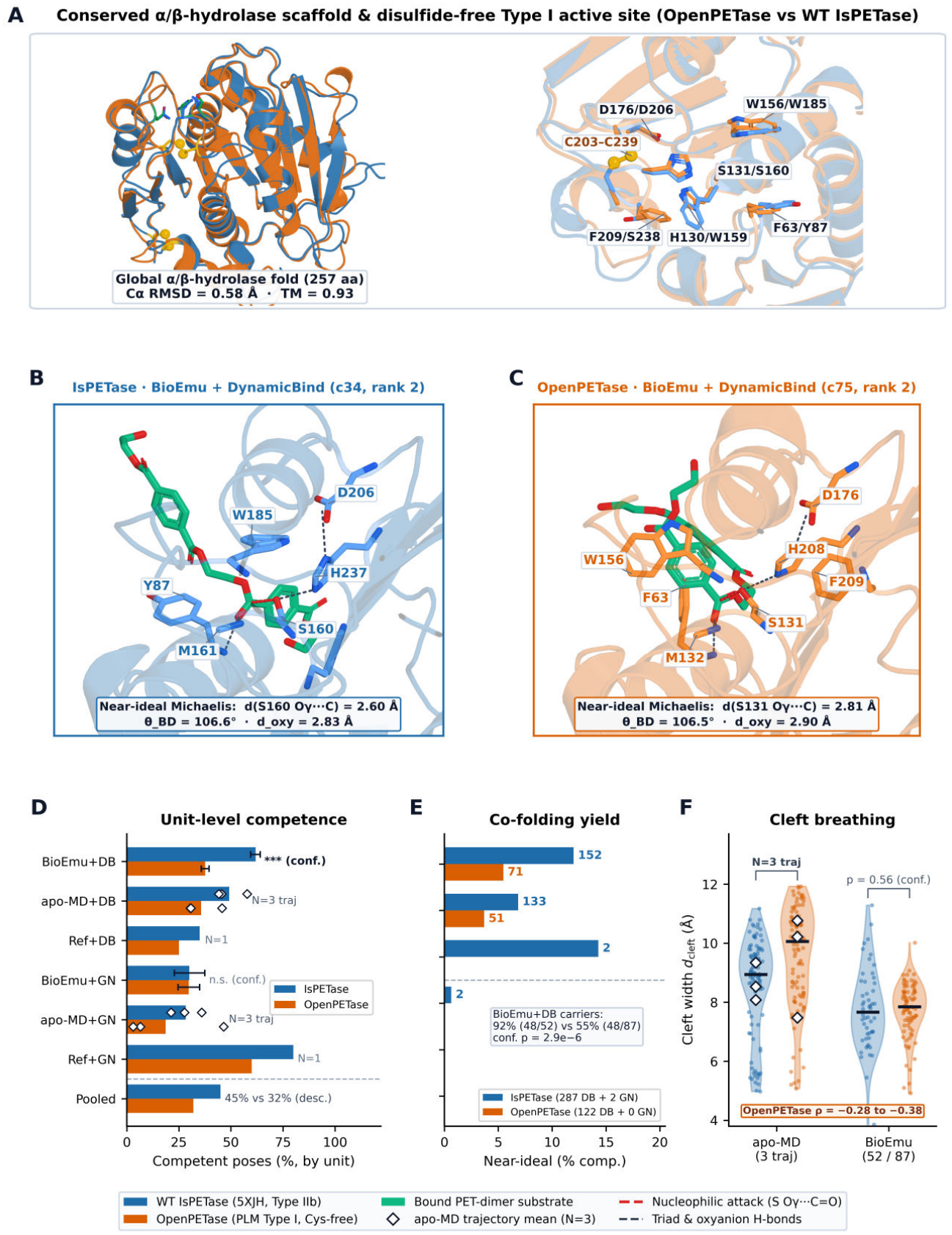
**Structural conservation, near-ideal Michaelis co-folding, and unit-matched conformational triage across 341 receptor conformers (20,277 PET-dimer poses). A,** Global C*α* superposition (left; core RMSD = 0.58 Å , TM-score = 0.93) and active-site architecture (right; single-letter residue labels, OpenPETase/WT *Is*PETase) of wild-type *Is*PETase (5XJH, steel blue, Type IIb) and cysteine-free OpenPETase (amber-orange, Type I; 257-residue mature sequence A1–P257). B, C, Active-site views of near-ideal PET-dimer Michaelis complexes from BioEmu + DynamicBind co-folding for *Is*PETase (ispetase_c34, rank 2; **B)** and OpenPETase (OpenPETase_c75, rank 2; **C)**. **D,** Unit-level geometrically competent pose percentages across all six receptor-ensemble × generator arms and descriptive pooled totals. Error bars and inferential stars are shown strictly for independent BioEmu conformer ensembles (*N* = 52 vs. 87; 10,000-replicate conformer-cluster bootstrap 95% CIs; ***, Holm-adjusted conformer Mann–Whitney *p*_Holm_ = 8.0 × 10^−20^ ; n.s., *p*_Holm_ = 0.94); white diamonds denote individual trajectory means across the three independent 300-ns apo-MD trajectories (*N* = 3, descriptive), and static reference arms (*N* = 1 structure) are descriptive. **E,** Yield of strict near-ideal Michaelis complexes among competent poses (*Is*PETase: 287 DynamicBind + 2 GNINA; OpenPETase: 122 DynamicBind + 0 GNINA), with BioEmu + DynamicBind conformer-carrier rates (48*/*52 vs. 48*/*87 conformers) inset. **F,** Active-site cleft width (*d*_cleft_) distributions showing individual apo-MD trajectory means (white diamonds, *N* = 3, descriptive), BioEmu conformer Mann–Whitney *p* = 0.56, and OpenPETase Spearman cleft-gating correlations (*ρ*).

To investigate how these conformational differences might influence PET-dimer binding, we evaluated more than 20,000 predicted substrate-binding poses using rigid-receptor GNINA [49] docking and flexible DynamicBind [50] co-folding. Because multiple docking poses were generated from individual protein conformations, formal statistical comparisons were performed at the independent BioEmu conformer level, while the apo-MD trajectories and pooled pose distributions were summarized descriptively (Methods; Table S7). Conventional docking and affinity scores provided limited discrimination between OpenPETase and *Is*PETase (Figure S7). However, evaluating predicted complexes according to catalytic attack geometry, oxyanion-hole engagement, and steric compatibility revealed differences in potentially productive substrate positioning. Rigid-receptor docking rarely recovered near-ideal Michaelis-like arrangements, whereas flexible co-folding identified substantially more such complexes for both enzymes (Figure 5E; Figures S9 and S8). These findings suggest that conformational flexibility is important for accommodating PET-dimer substrates, although geometric plausibility alone does not establish catalytic activity (Table S8).

Across the pooled docking ensembles, *Is*PETase exhibited a higher proportion of geometrically competent poses than OpenPETase (45.0% versus 31.9%). This difference depended on the conformational ensemble and docking method. Under rigid GNINA docking of BioEmu conformers, the two enzymes exhibited comparable competence, whereas flexible DynamicBind co-folding favored *Is*PETase, with 61.8% competent poses compared with 37.6% for OpenPETase (Figure 5D,E). The apo-MD analyses further suggested that wider OpenPETase cleft conformations were associated with reduced docking competence, while its closed-cleft trajectory achieved competence comparable to *Is*PETase (Figure 5F; Figure S7C). Nevertheless, selected OpenPETase conformations accommodated PET-dimer substrates in near-ideal Michaelis-like geometries closely resembling those of *Is*PETase (Figure 5B,C; Figure S8; Table S8). Together, these observations suggest that OpenPETase retains the structural capacity for productive substrate binding, although geometrically competent conformations were less frequently sampled under some of the computational conditions examined.

### Interfacial capture on amorphous PET and active-site integrity in the adsorbed state

To investigate how OpenPETase interacts with a polymeric substrate despite its lower predicted binding competence in solution, we performed replicated, unrestrained all-atom molecular dynamics simulations in the presence of an amorphous PET (aPET) surface (Figure 6). Simulations were conducted at 50^◦^C to enhance polymer-chain mobility and interfacial sampling, rather than to reproduce the experimental PET-depolymerization conditions at 37^◦^C. This temperature was also slightly above the apparent melting temperature measured for OpenPETase (Figure S4). Both enzymes adsorbed to the PET surface in most replicas, although their subsequent interfacial behavior differed. While *Is*PETase satisfied the predefined contact-stationarity criterion within 30 ns, OpenPETase continued to reorganize its surface interactions and did not satisfy this criterion before the 50-ns simulation cutoff (Figure 6C; Figure S10A,D). We therefore used the duration-matched 30-ns trajectories for primary comparisons, with the extended OpenPETase simulations providing a secondary assessment of interfacial consolidation (Tables S9 and S10). An additional analysis confirmed that an extra C-terminal residue in the simulated OpenPETase construct had negligible contributions to the principal interfacial observations (Table S12).

**Fig. 6:**
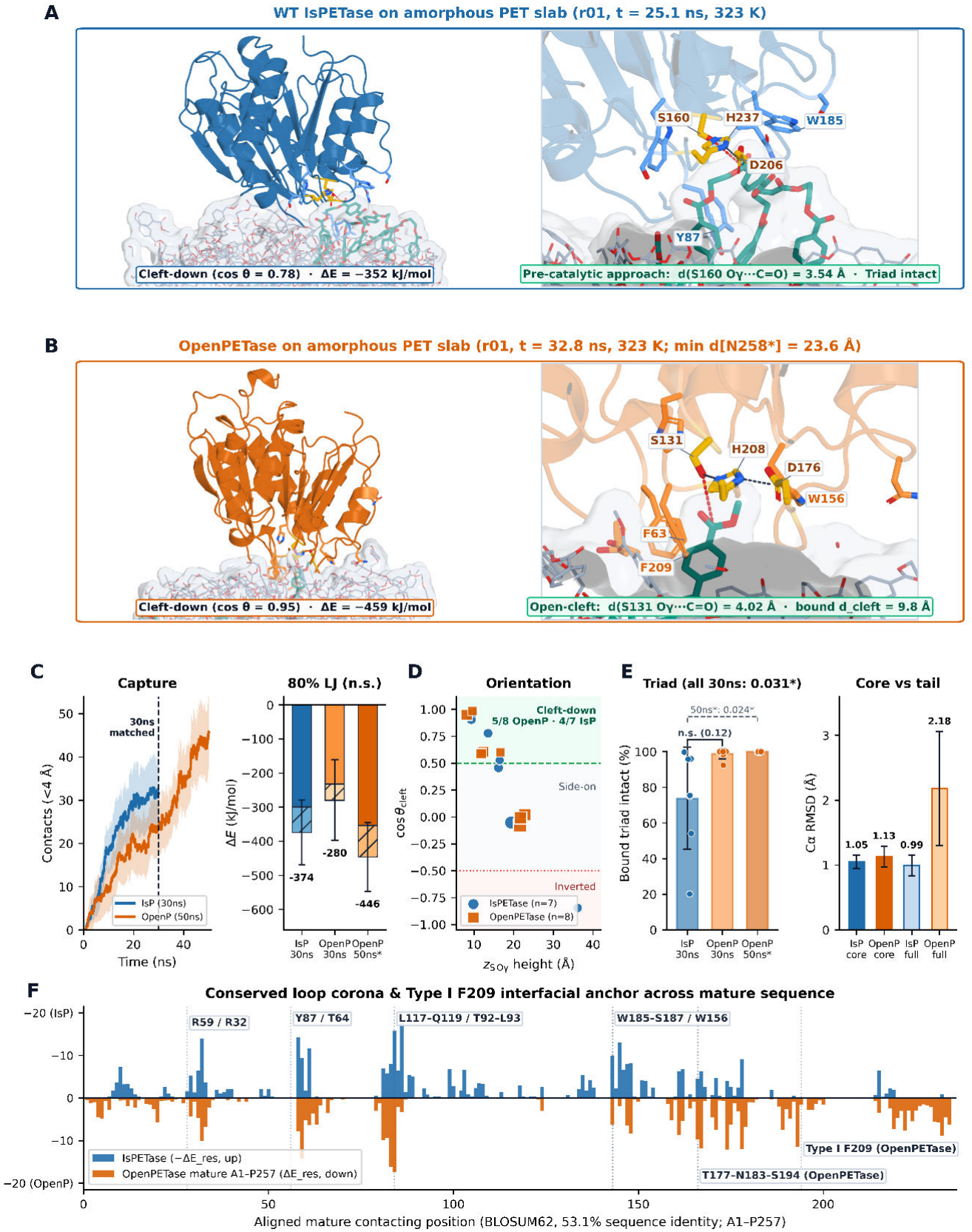
**Amorphous PET (aPET) interfacial capture, mature-sequence residue footprint, and duration-matched versus ceiling catalytic-triad geometry. A, B**, Side-on interfacial snapshots (left) and catalytic-cleft zoom-ins (right; single-letter residue labels) of productive cleft-down adsorption on the 146-chain aPET slab at 323.15 K for *Is*PETase (r01, *d*min = 3.54 Å; **A)** and OpenPETase (r01, *d*min = 4.02 Å, cutoff-isolated with min *d*[N258* ] = 23.6 Å, replica-mean bound *d*cleft = 9.8 Å; **B)**. **C,** Heavy-atom contact build-up (vertical dashed line marks the primary 30 ns duration-matched checkpoint; *Is*PETase converged at 30 ns, whereas OpenPETase was stopped at the preset 50 ns ceiling; left) and bound interaction energy decomposition (Δ*E*LJ + Δ*E*Coul at primary 30 ns matched and secondary 50 ns* ceiling; *p*Holm = 1.00; right; IsP, *Is*PETase; OpenP, OpenPETase). **D,** Orientation regime map (cos *θ*cleft vs. catalytic S O*γ* height *z*S O*γ* ). **E,** Bound-state catalytic-triad occupancy (left) displaying both the primary duration-matched 30 ns comparison (solid bracket: bound *p*Holm = 0.12, not significant, whereas all-frame 30 ns occupancy gives *p*Holm = 0.031^∗^ and mean S–H distance gives *p*Holm = 0.015∗ ) and the secondary unequal-duration 50 ns* ceiling comparison (dashed bracket: *p*Holm = 0.024^∗^), alongside short-timescale core (15–240) versus full-chain C*α* RMSD (right). **F,** Mirrored sequence-aligned per-residue binding energy profile (Δ*E*res) across mature sequence positions (A1–P257 in OpenPETase).

At the matched 30-ns checkpoint, OpenPETase generally exhibited fewer surface contacts and less favorable calculated interaction energies than *Is*PETase, although these differences were not statistically significant after correction for multiple comparisons. Continued simulation allowed OpenPETase to develop a more extensive interfacial footprint (Figure 6C; Table S9). Both enzymes frequently adopted cleft-down orientations that positioned their catalytic sites toward the polymer surface, with individual trajectories bringing the catalytic serine into close proximity to accessible PET ester groups (Figure 6A,B,D; Figure S10B,C). Residue-level interaction analysis further identified contributions from conserved substrate-binding regions, the catalytic Asp loop, and Type I-specific features including F209, suggesting that multiple regions of OpenPETase participate in polymer-surface recognition (Figure 6F; Figure S11A; Table S11).

Surface engagement was also associated with changes in active-site cleft geometry. OpenPETase generally maintained a wider cleft than *Is*PETase and tended to sample more open conformations following adsorption, whereas the *Is*PETase cleft remained comparatively unchanged. Although these differences did not remain statistically significant after multiple-testing correction, they are consistent with the possibility that increased cleft flexibility facilitates the accommodation of polymer segments at the interface (Figure S10F; Table S9). These comparisons were evaluated at the replica level to avoid treating correlated simulation frames as independent observations.

A more pronounced difference emerged in the preservation of catalytic-triad geometry during PET-surface interactions. Although both enzymes maintained closed catalytic triads throughout nearly all bulk-solution simulations, OpenPETase exhibited shorter catalytic Ser–His hydrogen-bond distances and greater overall triad occupancy during the duration-matched interfacial simulations. These differences remained significant after correction for multiple comparisons (Figure 6E; Table S9). When considering only adsorbed frames, the difference in triad occupancy did not remain significant at the matched 30-ns checkpoint, but reached adjusted significance in the secondary comparison incorporating OpenPETase’s longer 50-ns trajectories. Despite local flexibility in its terminal regions, OpenPETase also retained a relatively stable central *α/β*-hydrolase core throughout the simulations (Figure 6E; Figure S10E). This short-timescale structural integrity should not be interpreted as evidence of thermodynamic stability.

Together, the bulk-phase docking and PET-surface simulations suggest a possible structural basis for the experimental behavior of OpenPETase. Its flexible catalytic cleft may facilitate access to soluble ester substrates such as *p*NPA (Figures 3 and S3), while productive surface orientations, interactions involving F209, and preservation of catalytic-triad geometry may contribute to its activity toward polymeric PET (Figure 4). These observations provide a testable mechanistic hypothesis rather than a demonstrated explanation of catalytic performance, since the simulations do not directly measure bond cleavage or reproduce the experimental reaction conditions. Further investigations of PET-surface adsorption, targeted mutagenesis, and purified enzyme kinetics will be needed to evaluate these proposed relationships.

## 3 Discussion

In this study, we developed an integrated computational and experimental framework for generating functional PET hydrolases through family-specific fine-tuning of an autoregressive PLM. By combining large-scale metagenomic sequence mining, generative sequence modeling, and multi-stage computational filtering, we identified a novel PETase candidate, OpenPETase, that retained experimentally detectable activity toward polymeric PET. OpenPETase shared 74% sequence identity with its closest sequence in the fine-tuning dataset, indicating that the model generated a sequence distinct from its training examples while preserving the structural and functional characteristics of the PET hydrolase family. Although its PET-depolymerization performance did not approach that of established engineered PETases, its activity was comparable to that of wild-type IsPETase under the tested conditions. These findings demonstrate the feasibility of generating functional PET hydrolase sequences through family-adapted protein language modeling and establish OpenPETase as a potential starting point for subsequent enzyme engineering.

The potential value of family-specific adaptation is particularly relevant in the context of recent general-purpose protein generative models. For instance, Pinal demonstrated the generation of functional PET hydrolases from natural-language descriptions [36], while an earlier preprint reported PET-depolymerization activities below wild-type IsPETase for the candidates evaluated in that version [51]. In comparison, our family-adapted model generated OpenPETase, which exhibited PET-depolymerization activity comparable to wild-type IsPETase under our experimental conditions. Although differences in experimental protocols and candidate sets preclude direct performance comparisons, these findings support further investigation of family-specific adaptation as a strategy for generating functional PET hydrolases.

Future work could build upon OpenPETase through targeted mutagenesis, structure-guided design, or further generative optimization aimed at improving thermal stability, soluble expression, and catalytic performance toward polymeric PET. In particular, its experimentally validated activity and conserved catalytic architecture provide a starting point for investigating sequence modifications that improve PET-substrate recognition and hydrolysis. Extending the workflow to additional PET hydrolase sequence groups, incorporating direct experimental feedback into candidate selection, and benchmarking against unmodified protein language models would further clarify the generalizability and advantages of family-specific generative design. Such investigations could establish whether this approach can consistently provide functional starting sequences for enzyme engineering across a broader range of catalytic families.

Overall, our findings demonstrate that family-specific protein language model fine-tuning can be used to generate sequence-distinct PET hydrolase candidates with experimentally validated activity toward polymeric PET. Rather than producing an enzyme immediately suitable for industrial application, the present framework provides a complementary route to functional sequence discovery and establishes a foundation for subsequent optimization of computationally generated PET-degrading enzymes.

## 4 Methods

### 4.1 Computational Design and Characterization

#### Fine-tuning dataset curation

To curate a high-quality PETase-family dataset for protein language model fine-tuning, we performed a sequence-based homology search against CureCraft Atlas v1 using HMMER [52]. A PETase-specific HMM profile was constructed from curated PETase sequences collected from two previously reported sources [41, 42]. The combined sequence set was used to generate a profile representing conserved sequence features characteristic of the PETase family.

Candidate homologs were identified from the HMMER domain-level output using three filtering criteria. A sequence was retained only if the corresponding domain alignment had an E-value below 1 × 10^−5^, a bit score of at least 40, and a query coverage greater than 70%. Query coverage was calculated as the fraction of the HMM profile spanned by the aligned region, using the start and end coordinates of the profile alignment. Requiring substantial profile coverage was intended to exclude short or fragmented local matches that exhibited statistically significant similarity but did not represent the broader conserved sequence characteristics of the PETase family. Sequences failing to satisfy any of these criteria were excluded from subsequent analyses. Application of this procedure resulted in a final dataset comprising 47,387 putative PETase-family sequences.

#### PLM fine-tuning

For family-specific fine-tuning, we adopted a strategy analogous to recent PLM-based gene editor design frameworks [40]. The PETase-family sequences curated from CureCraft Atlas v1 were used to fine-tune the pretrained ProGen2-small model (151 million parameters) [43]. The original ProGen2 architecture, implementation, and pretrained weights were obtained from the official repository (https://github.com/salesforce/progen/tree/main/progen2) and adapted to the PyTorch Lightning framework for fine-tuning. Prior to model training, the curated sequences were clustered using MMseqs2 [53] at two sequence identity thresholds, 50% and 90%, to support both stringent out-of-distribution evaluation and redundancy-aware partitioning of the training data.

The dataset was partitioned into training, validation, and out-of-distribution (OOD) subsets using the resulting sequence clusters. To evaluate the model’s ability to generalize beyond closely related sequence space, 5% of the dataset was reserved for the OOD subset at the level of the 50% sequence identity clusters. By assigning entire low-identity clusters to the OOD subset, rather than randomly sampling individual sequences, close homologs of the held-out sequences were prevented from appearing in the training data. The remaining sequences were subsequently partitioned into training and validation subsets according to the 90% identity clusters, thereby reducing sequence-level redundancy between the two subsets.

To mitigate representation bias arising from highly populated homologous groups, sequences in the training set were sampled with probabilities inversely proportional to the sizes of their respective 90% identity clusters. This cluster-balanced sampling strategy reduces the dominance of overrepresented sequence families and increases the relative contribution of sequences from sparsely populated regions of sequence space. As an additional data augmentation strategy, sequences were presented to the model in both N-to-C and C-to-N orientations during fine-tuning.

Model parameters were optimized using Adam with a maximum learning rate of 5 × 10^−5^, following a 1,000-step linear warmup and subsequent cosine learning-rate decay. Fine-tuning was performed for 6,825 optimization steps with a maximum sequence length of 1,024 tokens. Complete training hyperparameters, software versions, and implementation details are provided in Table S2.

#### Sequence sampling

Following fine-tuning, PETase sequences were generated autoregressively using the family-adapted PLM. Generation was performed independently in both the N-to-C and C-to-N directions, consistent with the bidirectional sequence augmentation used during training. Sequences generated in the reverse orientation were subsequently converted to the standard N-to-C direction prior to downstream analysis.

Sampling was performed with a temperature of 1.0 to promote sequence diversity while retaining family-specific sequence characteristics. Generation was terminated upon emission of the end-of-sequence (EOS) token or when the predefined maximum sequence length was reached. In total, approximately 250,000 PETase candidate sequences were generated and subjected to subsequent computational filtering and selection.

#### Statistical Comparison of Structural Metrics

Effect sizes for Mann–Whitney *U* comparisons of structural metrics in Figure 2 were expressed as rank-biserial correlations, calculated as 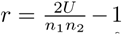, with positive values indicating higher values in the generated sequence group. The 95% confidence intervals were estimated using 10,000 independent bootstrap resamples of structures within each group.

#### Post-generation in silico filtering

To ensure the biological viability and structural fidelity of the generated candidates, we implemented a strictly sequential, multi-step filtering pipeline. First, the initial pool is screened to immediately discard any sequences containing non-canonical or unknown amino acids. Next, degenerate sequences are removed by evaluating k-mer repetition thresholds. Following this, the pipeline applies consecutive alignment-based filters to guarantee homology and domain integrity: candidates are first discarded if their Hidden Markov Model (HMM) profile alignment yields a bit score below 40 or an alignment coverage under 70%, and subsequently eliminated if their BLAST query or target coverage falls below 80% against the training corpora. These filters narrowed the pool from 250k sequences to 47,815 sequences.

Candidates were screened for a structure-guided sequence motif adapted from the M1–M5 motif series of Alam et al. [44], comprising the [PG]G[YF] oxyanion-hole signature, the G-x-S-M-G-G-G-G nucleophile elbow carrying the catalytic serine, an aromatic clamp residue, the catalytic aspartate and histidine completing the Ser–Asp–His triad, and a C-terminal [ND]xDxR[YF]xx[CY] element, under the inter-motif spacing constraints defined in the source work:

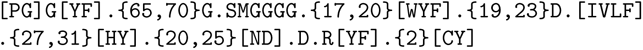

The surviving candidates were then screened on physicochemical properties and ProteinMPNN scores, following strategies previously employed to prioritize computationally designed proteins for experimental evaluation [45], and on TM-score to a reference PET hydrolase structure. This pipeline yielded the 27 candidates carried forward to experimental characterization.

#### Phylogenetic tree analysis

To investigate the evolutionary placement of the generated candidate OpenPETase relative to previously characterized PETase-like enzymes, phylogenetic analysis was performed using PETase-related sequences reported by Joo et al. [20] together with the OpenPETase sequence. Multiple sequence alignment (MSA) was performed using MAFFT [54] with the global-pairwise alignment strategy and iterative refinement. Following alignment, columns containing gaps in more than 5% of the sequences were removed to reduce the influence of poorly aligned or highly insertion-rich regions on phylogenetic inference. The resulting gap-filtered alignment was used to construct a maximum-likelihood phylogenetic tree with IQ-TREE 2 [55]. The optimal amino-acid substitution model was selected automatically using ModelFinder Plus (-m MFP). Branch support was evaluated using 1,000 ultrafast bootstrap replicates (-bb 1000) and 1,000 SH-like approximate likelihood ratio test (SH-aLRT) replicates (-alrt 1000). For visualization, ultrafast bootstrap support values were displayed at the corresponding internal branches of the phylogenetic tree.

#### Ensemble molecular docking and deep-learning co-folding

Mature wild-type *Is*PETase (PDB 5XJH [20], R34–S290, 257 residues) and ESMFold-modeled [56] mature OpenPETase (257-residue mature sequence A1–P257 corresponding to positions 39–295 of the 295-residue tagged construct; mean pLDDT = 95.2) were aligned globally (BLOSUM62), mapping triad S160–D206–H237 ↔ S131–D176–H208, oxyanion amides Y87/M161 ↔ F63/M132, and clamp W185 ↔ W156; *d*_cleft_ was measured between the six-membered ring centroids of W185/W156 and Y87/F63. Although the initial OpenPETase coordinate template retained one extra C-terminal residue (N258* beyond mature P257, leaving positions 1–257 unchanged), N258* lay 31.5 ± 1.6 Å (minimum heavy-atom distance 23.7 Å ) from catalytic S131 O*γ* across all 188 OpenPETase conformers and completely outside the 22 × 22 × 22 Å^3^ active-site docking box. Generative BioEmu v1.2 [48] backbones (100 independently sampled structures/enzyme) were repacked with H-Packer, relaxed in OpenMM (ff14SB) [57], and filtered for triad H-bond proximity (H–D *<* 4.0 Å , H–S *<* 5.0 Å ), retaining 52 (*Is*PETase) and 87 (OpenPETase) independent conformers. Explicit-solvent apo-MD (3 × 300 ns independent trajectories/enzyme, pH 8.0 HID tautomer) was run at 313 K (40 ^◦^C) and 1 bar—accelerating pocket sampling moderately above the 30–37 ^◦^C experimental assays—using AMBER ff19SB [58] with its native OPC water model [59] (0.15 M NaCl, 4 fs HMR step in GROMACS [60]), yielding 100 active-site C*α* cluster medoids per enzyme mapped to their three parent trajectories. A capped PET dimer (two internal esters, 32 heavy atoms; RDKit ETKDGv3/MMFF94s) was docked across all 341 conformers with GNINA v1.0 [49] (22×22×22 Å^3^ box, exhaustiveness = 16, 20 modes; 6,820 poses) and co-folded with DynamicBind [50] (40 complexes/conformer, 20 diffusion steps + OpenMM relaxation; 13,457 poses). Poses were geometrically competent at 2.5 ≤ *d*(S O*γ* · · · C_int_) *<* 6.0 Å , *d*_oxy_ *<* 4.0 Å , and heavy-atom *d*_min_ ≥ 2.2 Å , and near-ideal Michaelis when also satisfying *d <* 4.0 Å , |*θ*_BD_ − 107^◦^| *<* 20^◦^ [61], and *d*_oxy_ *<* 3.5 Å . To avoid pose-level pseudoreplication, statistical inference was matched strictly to the independent receptor sampling unit: for BioEmu arms (*N* = 52 vs. 87 independent conformers), per-conformer competence rates were compared via two-sided Mann–Whitney *U* tests (Holm-adjusted across the two BioEmu arms) with 10,000-replicate conformer-cluster bootstrap 95% confidence intervals, and near-ideal carrier frequencies (≥ 1 near-ideal pose/conformer) via conformer-level Fisher’s exact test; apo-MD arms (*N*_traj_ = 3 independent trajectories per enzyme), static references (*N* = 1), and pooled pose totals were summarized descriptively (Table S7).

#### Amorphous PET surface molecular dynamics simulations

An *xy*-periodic amorphous PET (aPET) slab (∼ 10.1 × 10.1 × 3.1 nm^3^, 22.9% *trans* ethylene glycol dihedrals) was generated by melt-quench annealing of 146 methyl-ester-capped PET decamer chains (C_100_H_82_O_40_, 32,412 polymer atoms; GAFF2 [62]). OpenPETase (carrying C-terminal N258* beyond mature P257, audited below) or wild-type *Is*PETase (AMBER ff19SB [58], pH 8.0) was placed ∼ 29 Å (catalytic S O*γ* to nearest ester carbon) above the slab in orthorhombic TIP3P water boxes (0.15 M NaCl; ∼ 152, 500 atoms); TIP3P was selected in place of OPC for compatibility with GAFF2 polyester solvation parameters and prior PET-interfacial MD protocols. Ten velocity-seeded NPT replicas (r01–r10) per enzyme were propagated in GROMACS 2026.2 [60] at 323.15 K (50 ^◦^C) and 1.0 bar (2 fs step, LINCS on H-bonds, PME electrostatics, 1.0 nm short-range LJ and real-space electrostatic cutoffs, V-rescale thermostat, semi-isotropic C-rescale barostat [63]) to promote nanosecond polymer surface mobility near hydrated PET *T*_g_. Under a preset 10 ns extension rule (50 ns upper ceiling), convergence required both zero newly adsorbed replicas (≥ 10 contacts *<* 4.0 Å ) and block-mean drift *<* 0.5 SD over the final two 5 ns blocks for contacts and *d*(S O*γ* · · · C_carbonyl_): *Is*PETase converged at 30 ns, whereas OpenPETase stopped at the 50 ns ceiling without meeting contact stationarity (drift 7.19 *>* 6.29). Between-enzyme comparisons therefore prioritize the duration-matched 30 ns checkpoint alongside OpenPETase’s secondary 50 ns ceiling. Final-5-ns protein–PET energies (Δ*E*_LJ_ + Δ*E*_Coul_) and mature per-residue footprints (Δ*E*_res_, positions A1–P257) were computed via gmx mdrun -rerun. All observables—including active-site cleft width *d*_cleft_, evaluated separately over bound frames, pre-adsorption unbound frames of the same adsorbing replicas (tested within-enzyme by two-sided paired Wilcoxon signed-rank test), and persistently non-adsorbed replicas—were aggregated strictly at the replica level. Between-enzyme comparisons across all *m* = 15 non-redundant quantitative observables in Table S9 used two-sided exact Mann–Whitney *U* (or Fisher’s exact) tests with Holm–Bonferroni family-wise error adjustment. To audit the dynamical influence of N258* without relying on post-hoc energy subtraction from contacting trajectories, min *d*(N258^∗^, PET) was tracked every 100 ps from *t* = 0 across r01–r10 (Table S10), and primary comparisons were verified on the subset of OpenPETase trajectories in which N258* remained strictly beyond the 10.0 Å short-range non-bonded cutoff at every frame (8/10 replicas over 0–30 ns; 6/10 over 0–50 ns; Table S12).

Effect sizes for Mann–Whitney *U* tests were expressed as rank-biserial correlations, calculated as 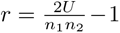 . For paired Wilcoxon signed-rank tests, matched-pairs rank-biserial correlations were calculated as the difference between the sums of positive and negative signed ranks divided by their sum. Effect sizes for Fisher’s exact tests were expressed as odds ratios. Associations evaluated using Spearman’s rank correlation were quantified using Spearman’s *ρ*. Effect sizes were calculated at the appropriate independent sampling-unit level.

#### Computational limitations

Several constraints qualify these computational interpretations. First, thermostable benchmarks from our experimental panel (FastPETase, HotPETase, ThermoPETase, and PHL7) were not simulated here; whether ensemble co-folding yield or interfacial triad retention ranks hyper-active engineered variants remains untested. Second, geometric pose competence does not measure chemical activation barriers (Δ*G*^‡^) or catalytic turnover (*k*_cat_), structure-prediction confidence (pLDDT) does not measure thermodynamic folding stability (Δ*G*_unfold_ or *T*_m_), and the absence of desorption over 30–50 ns reflects short-timescale residence rather than irreversible adsorption. Third, interfacial aPET simulations were conducted at a single elevated temperature (323.15 K / 50 ^◦^C, slightly above OpenPETase’s apparent *T*_m_ ≈ 48 ^◦^C in Figure S4) on an amorphous decamer slab in TIP3P water, differing from both the 313 K OPC bulk apo-MD and the 37 ^◦^C solid-PET assay; consequently, partial triad opening in adsorbed *Is*PETase cannot be attributed specifically to temperature, and the proposed mechanisms represent working hypotheses requiring experimental discrimination. Finally, OpenPETase’s interfacial contacts had not reached stationarity at the 50 ns ceiling, and although eight of ten 0–30 ns OpenPETase trajectories were strictly isolated from N258* beyond the 1.0 nm force cutoff (Table S12), sequence-corrected 257-residue (A1–P257) simulations are required to exclude residual C-terminal tail effects in late side-on trajectories (r04, r06, r08).

### 4.2 Experimental Characterization

All experimental procedures described in this section were performed by Adaptyv Bio, except for the thermal stability measurements, which were conducted in-house. The experimental procedures are detailed below.

#### Cell-free protein expression

Generated PETase candidates and reference PETases were expressed using an *E. coli*-based cell-free expression system. Expression reactions were incubated at 25^◦^C for 14 h with shaking at 1000 rpm and were supplemented with DsbC and oxidized glutathione (GSSG) to facilitate disulfide bond formation. Benchmark PETases were processed in parallel, and a cell-free reaction lacking DNA was included as a negative expression control.

#### Soluble protein quantification

Following expression, soluble enzyme concentrations were quantified directly from the crude cell-free reaction mixtures using a split-fluorescent-tag quantification system. Samples below the experimentally determined lower limit of quantification (LOQ; 2.5 *µ*M) were retained for subsequent activity screening but were not assigned a quantitative soluble enzyme concentration.

#### pNPA esterase activity assay

Esterase activity was evaluated using p-nitrophenyl acetate (pNPA) directly from crude cell-free expression mixtures. Reactions were performed in a final volume of 80 *µ*L in 50 mM Tris-HCl (pH 8.0) containing 1 mM pNPA and 10% acetonitrile. Samples were incubated at 30^◦^C and monitored continuously for 15 min by measuring the increase in absorbance at 405 nm associated with p-nitrophenol formation. Each sample was measured in four technical replicates. A no-DNA cell-free blank was assayed in parallel and subtracted from the sample traces to correct for background signal and spontaneous substrate hydrolysis.

#### pNPA activity analysis

Esterase activity was assessed directly in crude cell-free expression mixtures without protein purification. Initial hydrolysis rates were calculated from blank-subtracted absorbance traces by linear regression of ΔAbs_405_ as a function of time, with the regression anchored at *t* = 0. Fits were performed over a window of up to 15 min and were truncated at the final time point with raw absorbance below 2.5 AU to avoid the nonlinear range of the plate reader. A common fitting window was selected for each sample from the mean trace and applied to all corresponding replicates. The activity threshold was defined as three standard deviations (3*σ*) above the cell-free blank. A sample was classified as active only if it satisfied all of the following: a mean rate above the 3*σ* threshold, a minimum coefficient of determination across retained replicates of *R*^2^ ≥ 0.95, a coefficient of variation ≤ 25%, and at least two retained replicates. Replicate-level quality control was performed by the contract laboratory (Adaptyv Bio) and included assessment of differences in regression fit quality (*R*^2^), Grubbs’ test (*α* = 0.05), replicate variability and anomalous initial absorbance values. The laboratory’s original exclusion decisions, including manual quality-control exclusions, were retained without modification. A maximum of one replicate was excluded per quadruplicate. One replicate was excluded from 8 of the 31 constructs reported here, whereas all four replicates were retained for the remaining 23 constructs. Means and standard deviations were calculated from the retained technical replicates.

#### Thermal stability measurements

Thermal stability was measured by differential scanning fluorimetry (DSF). Purified protein (37 µM) was mixed with SyproTM Orange Protein Gel Stain (4.0×) in a BRANDTECHTM BRANDTM Transparent Lid PCR tube and inserted into a Bio-Rad CFX Opus 96 Real-Time PCR System. Temperature was ramped from 30 to 90 °C and the fluorescence was monitored using the FRET protocol. The fluorescence response (RFU) was plotted as a function of ramping temperature, and differentiated. The temperature at which the differential peaked was recorded as the melting temperature of the enzyme.

#### PET depolymerization assay

For PET-depolymerization assays, proteins produced using the cell-free expression system described above were purified using Strep-Tactin XT affinity beads. Following purification, enzyme concentrations were determined using a fluorescent protein-specific dye. PET-depolymerizing activity was evaluated using 3D-printed virgin PET substrates pretreated with 1 M NaOH for 1 h. Reactions were performed in 80 *µ*L volumes containing 50 mM glycine-NaOH (pH 9.0), 50 mM NaCl, and 10% (v/v) DMSO, with incubation at 37^◦^C and shaking at 150 rpm. A DNA-free cell-free reaction subjected to the same purification procedure was included as a negative control.

PET depolymerization was assessed by monitoring the release of soluble aromatic hydrolysis products through UV absorbance at 260 nm. Absorbance measurements were obtained before incubation (*t* = 0) and at subsequent assay time points, including the final endpoint at 40.5 h. Product concentrations were estimated using a calibration curve generated from purified mono(2-hydroxyethyl) terephthalic acid (MHET) standards (*A*_260_ = 0.000798 × [MHET] + 0.081, with concentration in *µ*M). Because absorbance at 260 nm does not distinguish individual aromatic PET hydrolysis products, the resulting concentrations were expressed as MHET equivalents. Samples exceeding the approximately 1.3 absorbance-unit linear measurement range were diluted tenfold and remeasured, with concentrations corrected for the dilution factor. The calibration-based lower limit of quantification was approximately 35 *µ*M MHET equivalents.

To account for differences in purified enzyme loading, product concentrations were additionally normalized by the corresponding enzyme concentrations, yielding cumulative product-to-enzyme ratios. These measurements were used to compare PET-depolymerizing activity among the generated candidates and reference PETases under the tested conditions. Enzyme loading was targeted at 150 nM; the concentrations actually achieved ranged from 96 to 150 nM and are reported for each construct in the deposited data. For 21 of the 31 constructs the purified protein concentration fell below the lower limit of quantification of the fluorescent dye assay (0.05 mg mL^−1^) and the limit value was substituted, so that the loading reported for these constructs is an upper bound and the corresponding product-to-enzyme ratio is a lower bound; all 21 fell below the PET activity threshold.

Each PET reaction was performed in four technical replicates. Replicate-level quality control was performed by Adaptyv Bio and included Grubbs’ test (*α* = 0.05), assessment of stalled reactions, replicate variability and anomalous initial absorbance values. The laboratory’s original exclusion decisions, including manual exclusions of measurements that did not exceed the Grubbs critical value, were retained without modification. A maximum of one replicate was excluded per quadruplicate. One replicate was excluded from 4 of the 32 samples, resulting in three or four retained technical replicates per sample. To assess the sensitivity of the comparison between OpenPETase and IsPETase to replicate exclusion, endpoint product concentrations were additionally calculated using all four technical replicates for both enzymes. All measured replicates, including those excluded, are given in the Source Data with the reason for each exclusion. The activity threshold was defined as the greater of the mean cell-free blank signal plus three standard deviations (3*σ* = 10.2 *µ*M MHET equivalents, *n* = 4 blank replicates) and the calibration-based limit of quantification (35 *µ*M MHET equivalents).

## Data Availability

The amino acid sequence of OpenPETase is available in the Zenodo release *Datasets, model weights and experimental data accompanying “Family-Specific Protein Language Model Fine-Tuning Enables the Generation of Functional PET-Degrading Enzymes”*, version v1 (https://doi.org/10.5281/zenodo.24714786) [64], under the Creative Commons Attribution 4.0 International licence (CC BY 4.0). The curated fine-tuning dataset and the experimental expression, esterase-activity and PET-depolymerization data generated in this study are deposited in the same release under CC BY 4.0. The CureCraft Atlas v1 is assembled from public sources under mixed terms: Logan v1.1 and Logan-50 under the AWS Open Data terms, OMG under CC BY-SA 4.0 and the MGnify under CC BY 4.0.

## Code Availability

The inference code and the fine-tuned model checkpoints used in this study are available at Zenodo, version v1 (https://doi.org/10.5281/zenodo.24714786) [64]. CureCraft’s original inference code is released under the MIT licence. CureCraft’s contributions to the fine-tuned model checkpoints are released under the Creative Commons Attribution–NonCommercial 4.0 International licence (CC BY-NC 4.0): the checkpoints are publicly downloadable, and commercial use is subject to separate permission. The checkpoints derive from ProGen2-small [43]; upstream material retains its applicable licences and notices, including the BSD-3-Clause licence of the ProGen2 release and the Apache-2.0 notices of any redistributed upstream modelling code. Licence texts, third-party notices and instructions for reproducing inference accompany the release. The custom code used for model fine-tuning and candidate filtering is proprietary to CureCraft and is not publicly available. It can be made available to editors and reviewers upon request for confidential peer review.

Third-party code and pretrained model parameters were used according to the instructions provided in their official GitHub repositories. The pretrained ProGen2-small model used for fine-tuning is available at https://github.com/salesforce/progen. The ESMFold code and pretrained model parameters used for protein structure prediction are available at https://github.com/facebookresearch/esm. The ProteinMPNN code and pretrained model parameters used for protein sequence scoring are available at https://github.com/dauparas/ProteinMPNN.

## Acknowledgements

We thank Ömer Faruk Ağca (CureCraft) for his administrative, financial, and logistical support and coordination throughout the project. We thank the Adaptyv Bio team for conducting the experimental expression and biochemical characterization of the PET hydrolase candidates. We acknowledge EuroHPC JU for awarding the project ID EHPC-AI-2024A04-095 access to the Leonardo supercomputer hosted by CINECA, Italy, through the AI and Data-Intensive Applications Access call. Part of the computing resources used in this work were provided by the National Center for High Performance Computing of Turkiye (UHeM) under grant number 1015062023.

## Declaration of generative AI and AI-assisted technologies in the manuscript preparation process

During the preparation of this manuscript, the authors utilized various generative AI tools to refine grammar, enhance academic language, and improve overall readability. Following the use of these tools, the authors carefully reviewed and revised the manuscript as appropriate and assumed full responsibility for the final published content.

## Supplementary Figures

**Fig. S1:**
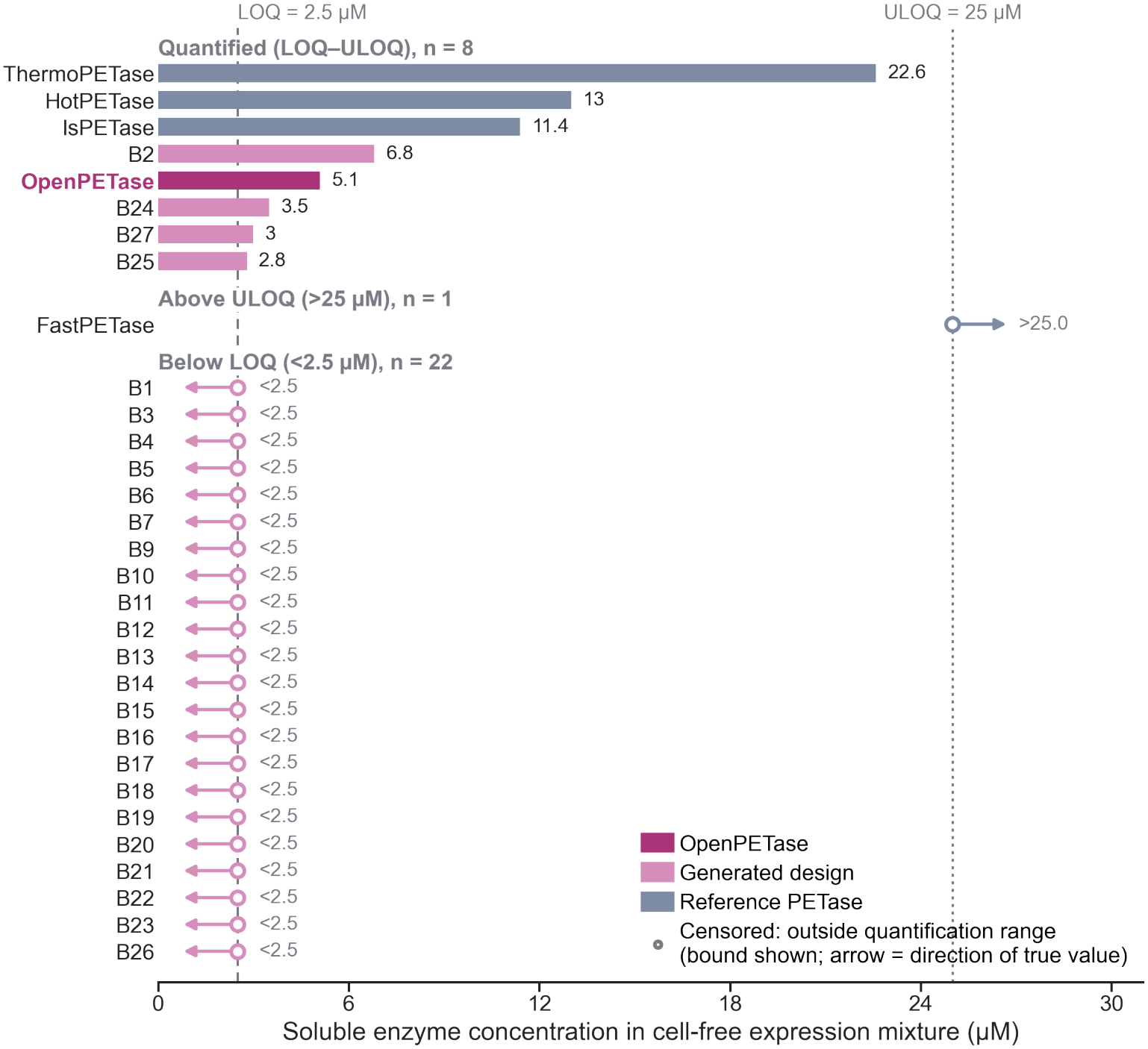
Soluble expression levels of generated PETase candidates and reference enzymes. Soluble protein concentrations were quantified in crude *E. coli*-based cell-free expression mixtures using a split-fluorescent-tag assay. Samples are grouped according to their quantification status: within the measurable range (2.5–25 *µ*M), above the upper limit of quantification (ULOQ; *>* 25 *µ*M), or below the lower limit of quantification (LOQ; *<* 2.5 *µ*M). Horizontal bars indicate measured concentrations for quantifiable samples, whereas open circles and arrows represent censored measurements, indicating the corresponding quantification boundary and the direction of the unknown true concentration. Values outside the quantifiable range should not be interpreted as exact concentrations. OpenPETase is highlighted in dark magenta, other generated candidates in light magenta, and reference PETases in blue-gray.

**Fig. S2:**
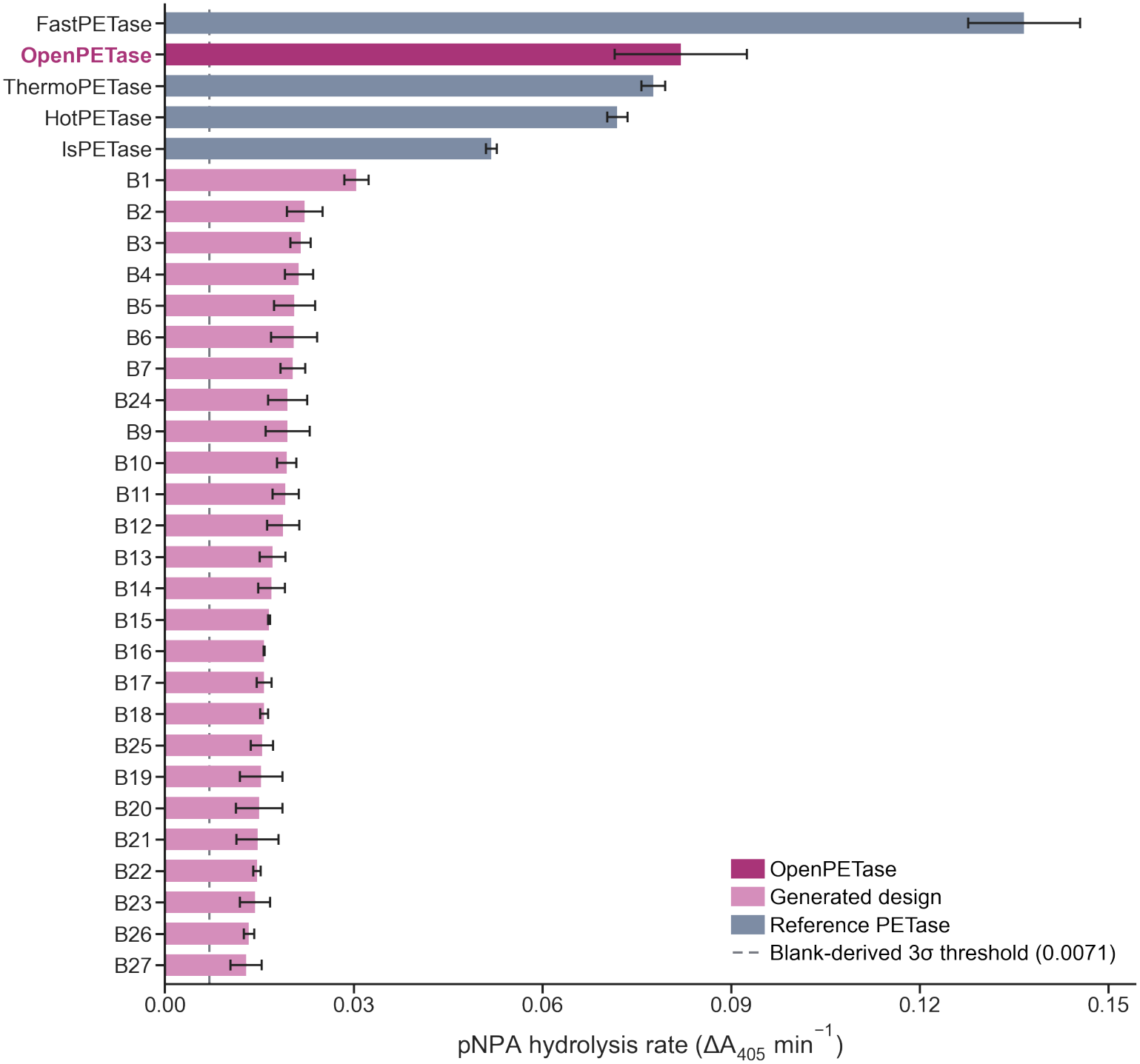
Complete pNPA esterase activity screening of generated PETase candidates and reference enzymes. Initial pNPA hydrolysis rates were measured in crude *E. coli*-based cell-free expression mixtures at 30^◦^C and pH 8.0 using 1 mM pNPA. Hydrolysis was monitored through the formation of p-NP at 405 nm. Horizontal bars represent mean blank-corrected initial hydrolysis rates (Δ*A*_405_ min^−1^), with error bars indicating standard deviations across the replicates retained after outlier screening (*n* = 3–4; see Methods). The dashed vertical line indicates the activity threshold defined as three standard deviations (3*σ*) above the cell-free blank (0.0071 Δ*A*_405_ min^−1^). OpenPETase is highlighted in dark magenta, other generated candidates in light magenta, and reference PETases in blue-gray. Although several generated candidates exhibited detectable esterase activity, OpenPETase showed the highest mean pNPA hydrolysis rate among the generated sequences.

**Fig. S3:**
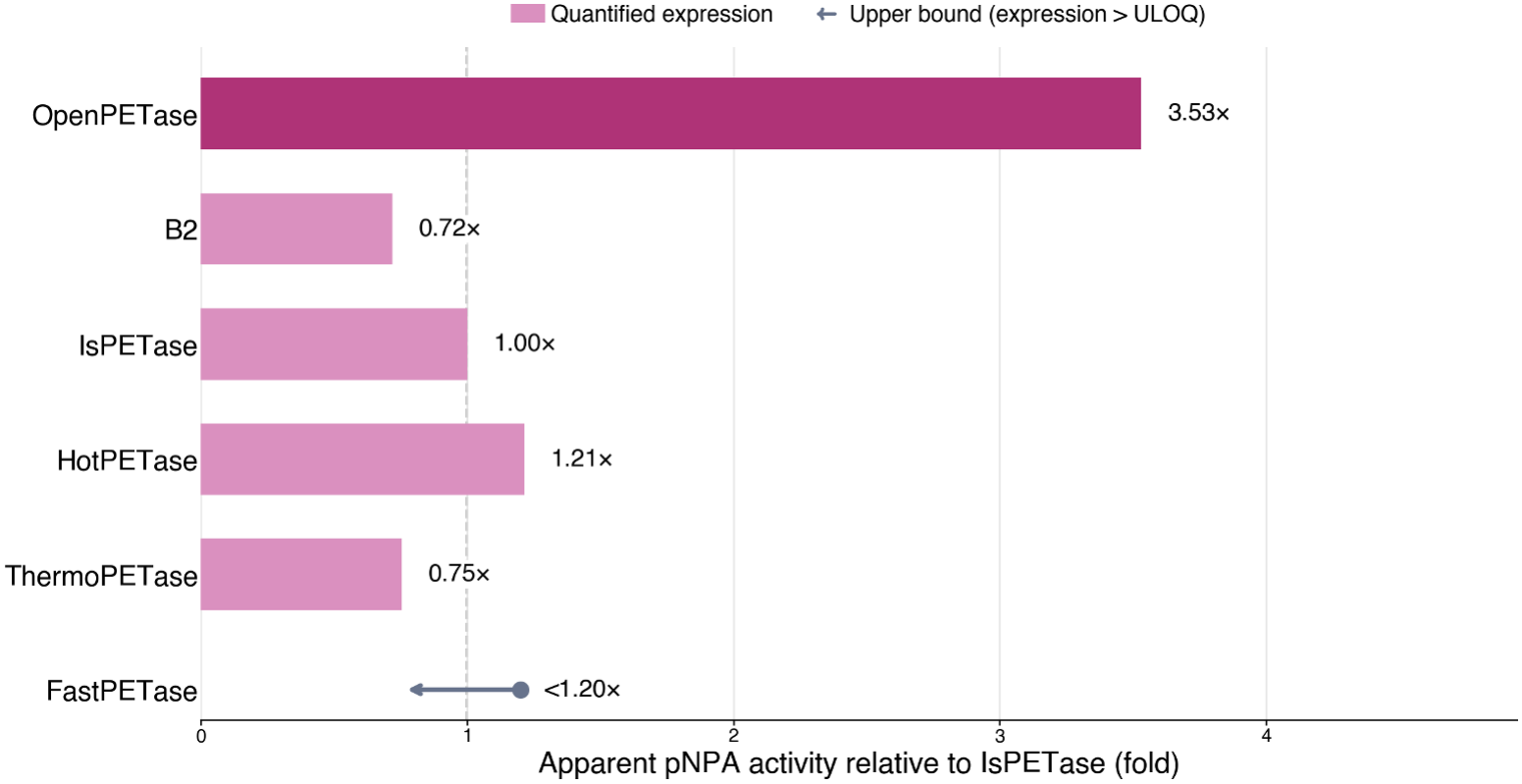
Relative apparent pNPA hydrolytic activity of selected generated candidates and reference PETases. Initial blank-corrected pNPA hydrolysis rates obtained from crude cell-free expression mixtures were normalized by the corresponding measured soluble enzyme concentrations and expressed relative to wild-type IsPETase (set to 1.0). OpenPETase exhibited approximately 3.5-fold higher apparent normalized activity than IsPETase. For FastPETase, the soluble enzyme concentration exceeded the upper limit of quantification (*>*25 µM); therefore, its relative activity is presented as an upper bound (*<*1.20-fold IsPETase). Accordingly, OpenPETase exhibited at least 2.9-fold higher apparent normalized activity than FastPETase under the tested conditions. These comparisons represent estimates of activity per unit of measured soluble enzyme and should not be interpreted as intrinsic catalytic constants.

**Fig. S4:**
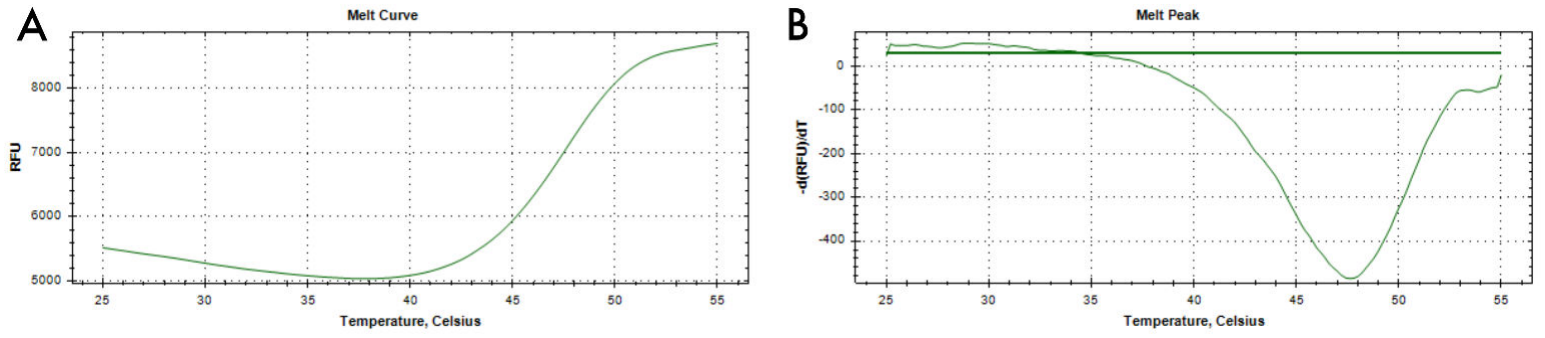
Thermal unfolding profile of the OpenPETase. (**A**) Fluorescence intensity (relative fluorescence units, RFU) as a function of temperature, showing a transition associated with protein thermal unfolding. (**B**) First derivative of the fluorescence signal with respect to temperature (−*d*(RFU)*/dT* ), revealing a pronounced transition minimum at approximately 48^◦^C. This minimum corresponds to the inflection point of the melting curve, indicating an apparent melting temperature (*T_m_*) of approximately 48^◦^C.

**Fig. S5:**
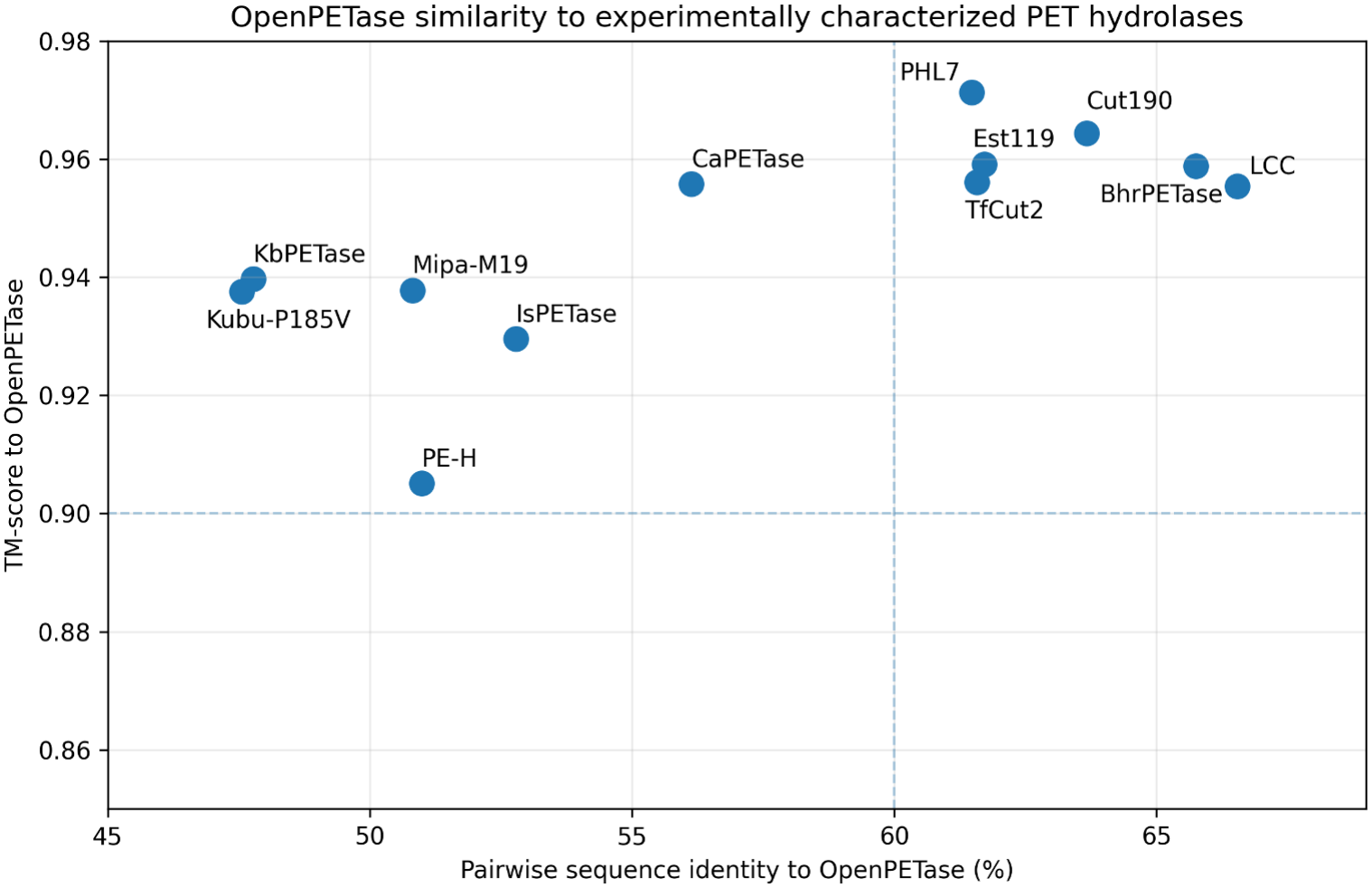
Sequence and structural similarity of OpenPETase to experimentally characterized PET hydrolases. Pairwise sequence identity and structural similarity between OpenPETase and a panel of experimentally characterized PET-degrading enzymes. Each point represents one reference enzyme, with pairwise sequence identity to OpenPETase shown on the *x*-axis and structural similarity, quantified by TM-score, shown on the *y*-axis.

**Fig. S6:**
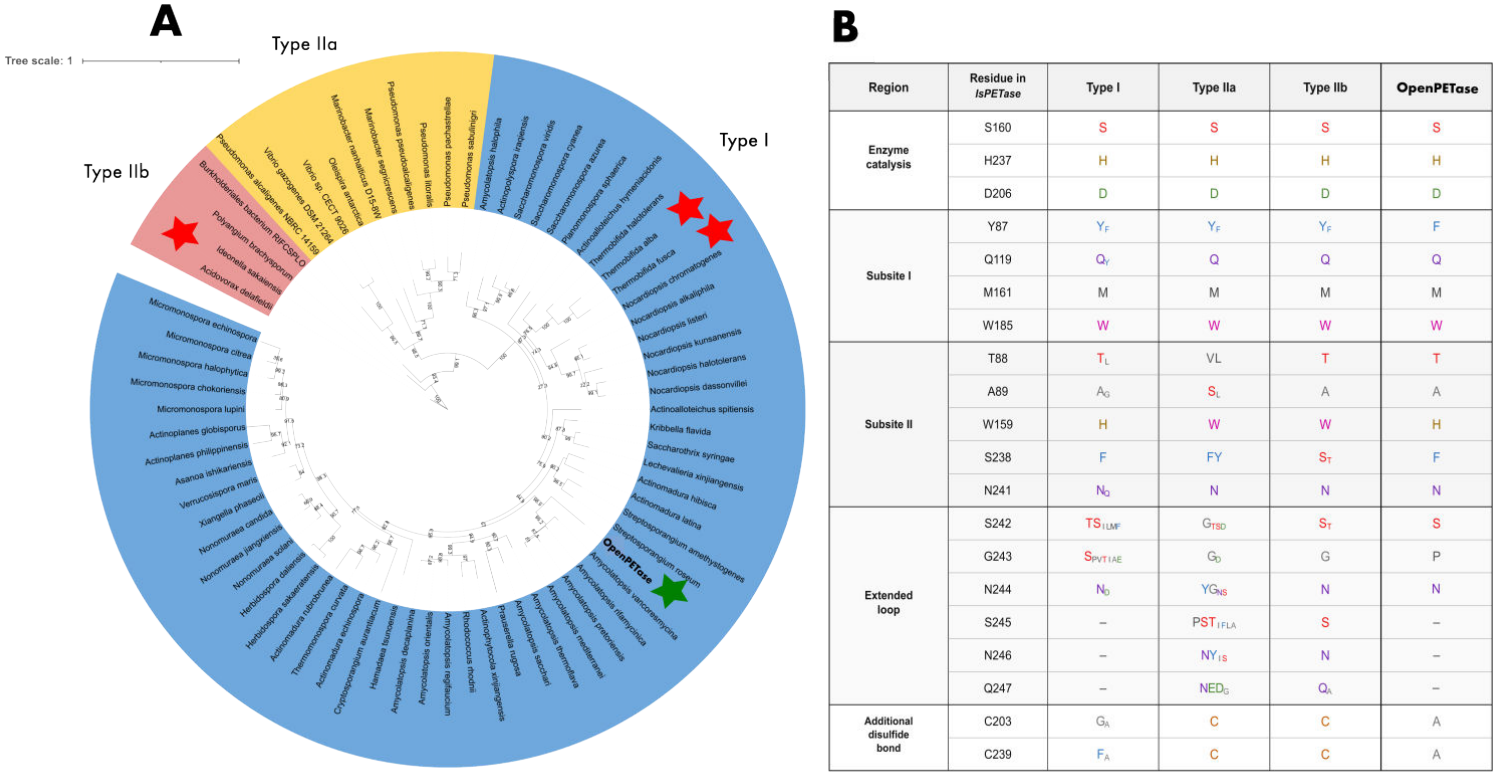
Phylogenetic placement and conservation of functional residues across PET hydrolase families. (A) Circular phylogenetic tree showing the evolutionary relationships among representative PET hydrolases, with colored regions distinguishing major phylogenetic groups. Red stars indicate selected well-characterized PET hydrolases reported in the literature, while the green star marks the computationally generated candidate OpenPETase. **(B)** Comparison of key catalytic and substrate-binding residues among Type I, Type IIa, and Type IIb PET hydrolases and OpenPETase. Residue positions are numbered according to wild-type *Is*PETase. The comparison includes the catalytic triad, substrate-binding subsites I and II, the extended loop region, and residues associated with the additional disulfide bond characteristic of Type II PET hydrolases. OpenPETase preserves the catalytic triad and several conserved substrate-binding residues while exhibiting features consistent with Type I PET hydrolases, including characteristic substitutions in subsite II and the absence of the additional disulfide bond. Dashes indicate absent residues at the corresponding alignment positions.

**Fig. S7:**
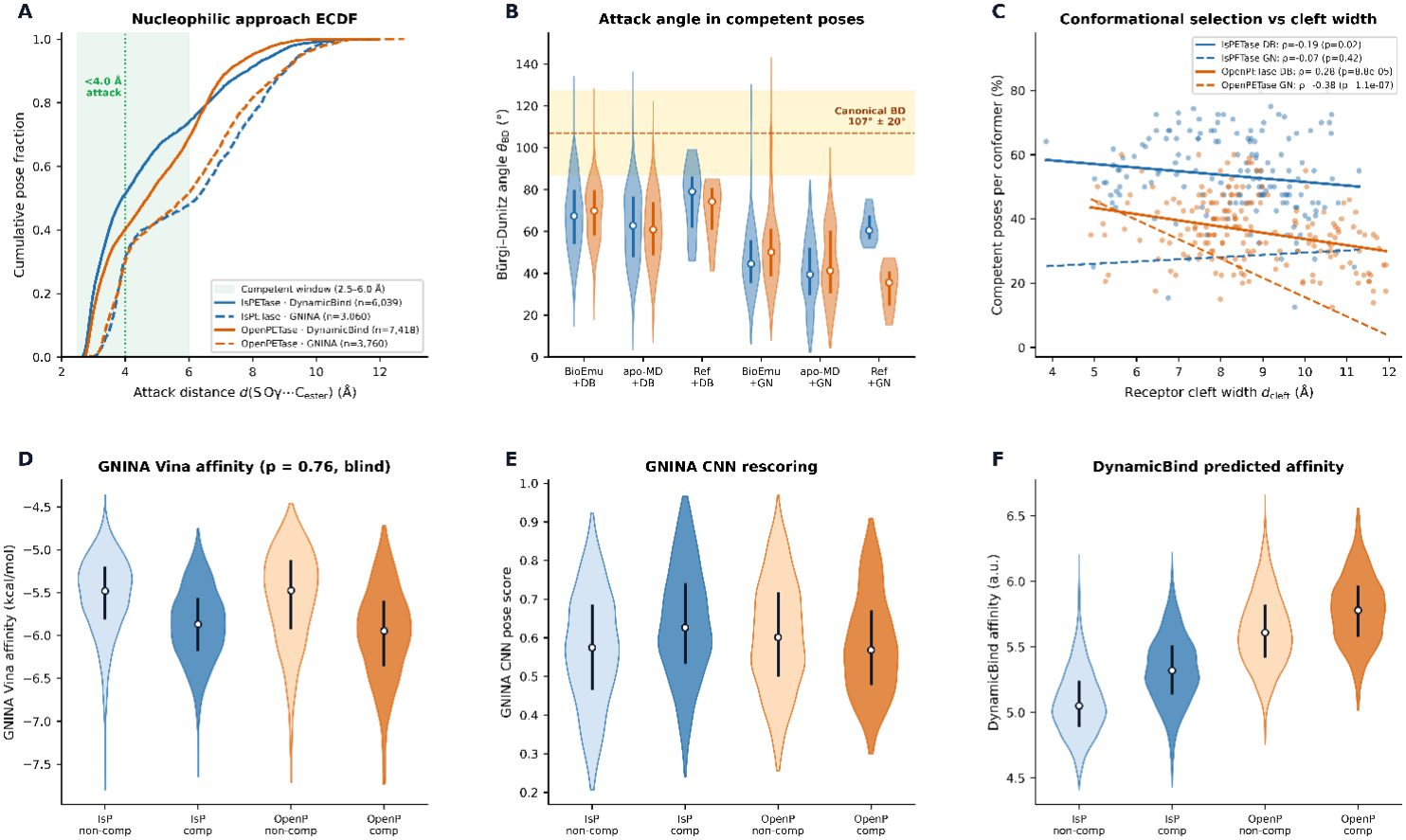
Extended geometric and scoring distributions across 20,277 PET-dimer docking and co-folding poses (341 receptor conformers). **(A)** Empirical cumulative distributions of nucleophilic approach distances, *d*(S O*γ* · · · C_ester_), across DynamicBind (solid lines) and GNINA (dashed lines). The shaded region indicates the geometrically competent distance window (2.5 ≤ *d <* 6.0 Å ), with the dotted line marking the 4.0 Å attack-distance threshold. (**B**) Bürgi–Dunitz attack-angle (*θ*_BD_) distributions among geometrically competent poses across all six receptor-ensemble and docking-method combinations. The shaded region indicates the canonical attack-angle range (107^◦^ ± 20^◦^). (**C**) Per-conformer geometric competence rate as a function of receptor cleft width (*d*_cleft_), with Spearman rank correlations (*ρ*) shown for each enzyme and docking method. (**D–F**) Predicted scoring distributions for geometrically competent and non-competent poses: (D) GNINA Vina affinity (kcal/mol), (E) GNINA CNN pose score, and (**F**) DynamicBind predicted affinity (arbitrary units). Panel (**D**) shows overlapping Vina affinity distributions between enzymes (*p* = 0.76; IsP, *Is*PETase; OpenP, OpenPETase). Blue represents wild-type *Is*PETase, and orange represents PLM-generated OpenPETase.

**Fig. S8:**
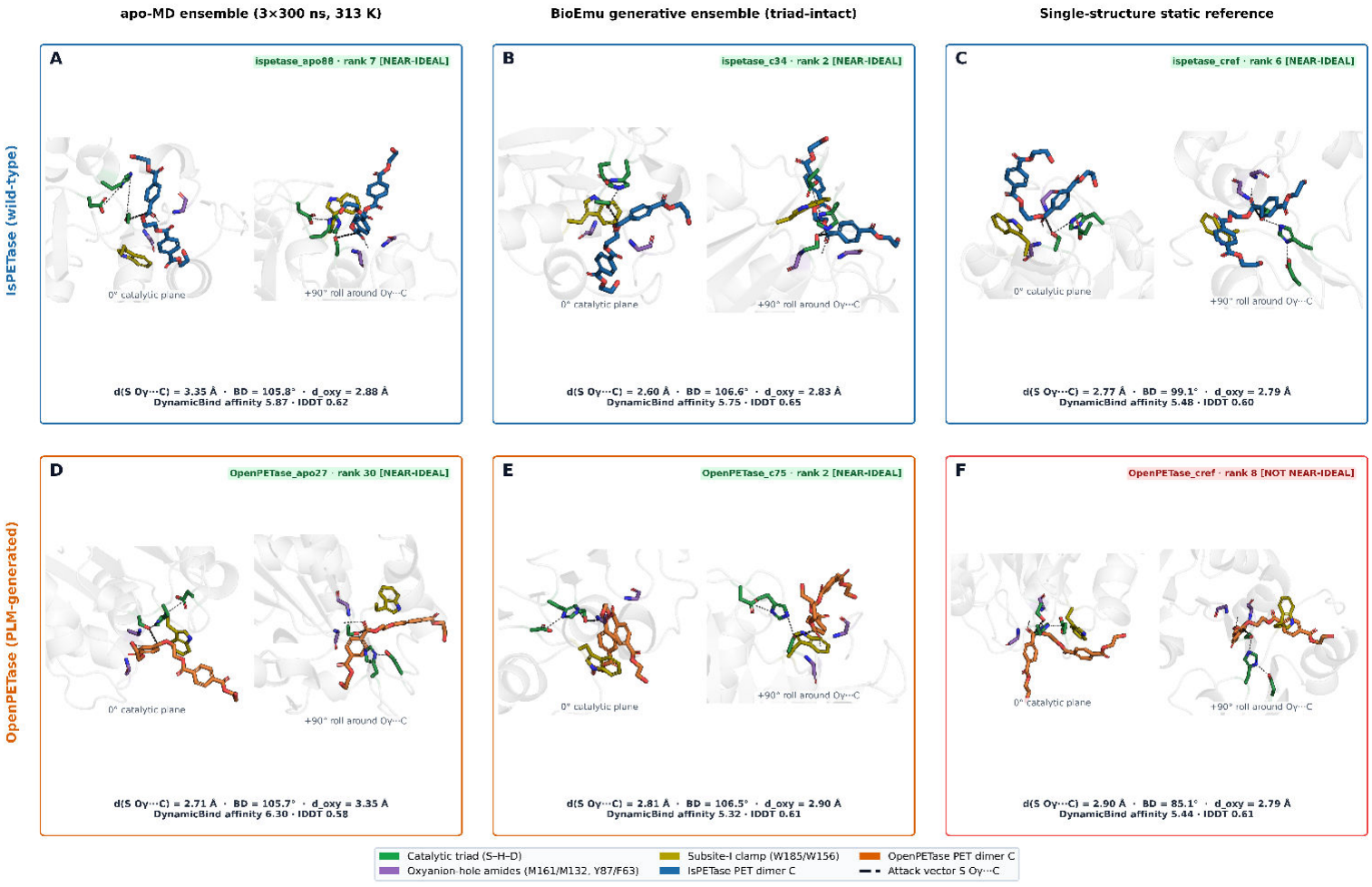
Representative top-ranked DynamicBind co-folded PET-dimer complexes across all six receptor-ensemble arms. Orthogonal catalytic-frame ray-traced views (0^◦^ catalytic plane and +90^◦^ rotation around the S O*γ*–C attack vector) are shown for wild-type *Is*PETase (**A–C**) and PLM-generated OpenPETase (**D–F**). The receptor ensembles comprise apo-state molecular dynamics (apo-MD, 313 K; **A,D**), BioEmu-generated conformers (**B,E**), and single-structure static references (**C,F**). Catalytic triad residues (S–H–D), oxyanion-hole amides, and substrate-clamp residues are highlighted alongside the bound PET dimer and nucleophilic attack vector. Five of the six representative complexes satisfy the near-ideal Michaelis geometry criteria (green labels). The OpenPETase static-reference complex (OpenPETase_cref, rank 8; **F**) does not meet these criteria, with a Bürgi–Dunitz attack angle of *θ*_BD_ = 85.1^◦^.

**Fig. S9:**
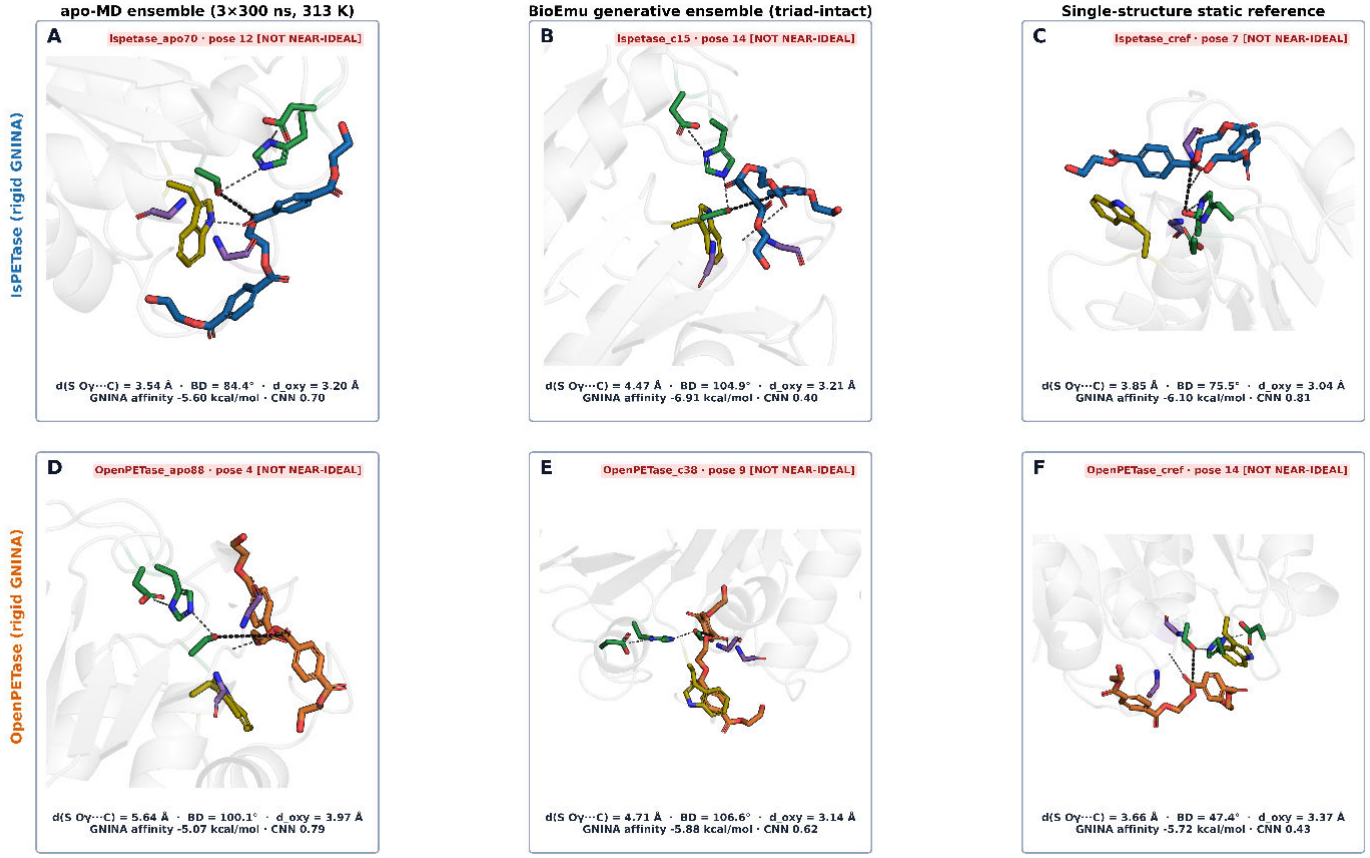
Representative top-ranked rigid-receptor GNINA PET-dimer docking poses across all six receptor-ensemble arms. Representative GNINA docking poses are shown for wild-type *Is*PETase (**A–C**) and PLM-generated OpenPETase (D–F) across apo-state molecular dynamics (apo-MD, 313 K; **A,D**), BioEmu-generated conformers (**B,E**), and single-structure static references (**C,F**). Catalytic-site residues and the bound PET dimer are displayed to illustrate the predicted nucleophilic approach geometry. None of the six representative complexes satisfies the near-ideal Michaelis geometry criteria. Deviations include suboptimal Bürgi–Dunitz attack angles (*θ*_BD_) and/or elongated nucleophilic approach distances [*d*(S O*γ* · · · C_ester_)], consistent with the geometric limitations observed among rigid-receptor docking poses (2 near-ideal in *Is*PETase and 0 in OpenPETase across 6,820 poses). GNINA Vina affinities (kcal/mol) and CNN pose scores are reported for each complex.

**Fig. S10:**
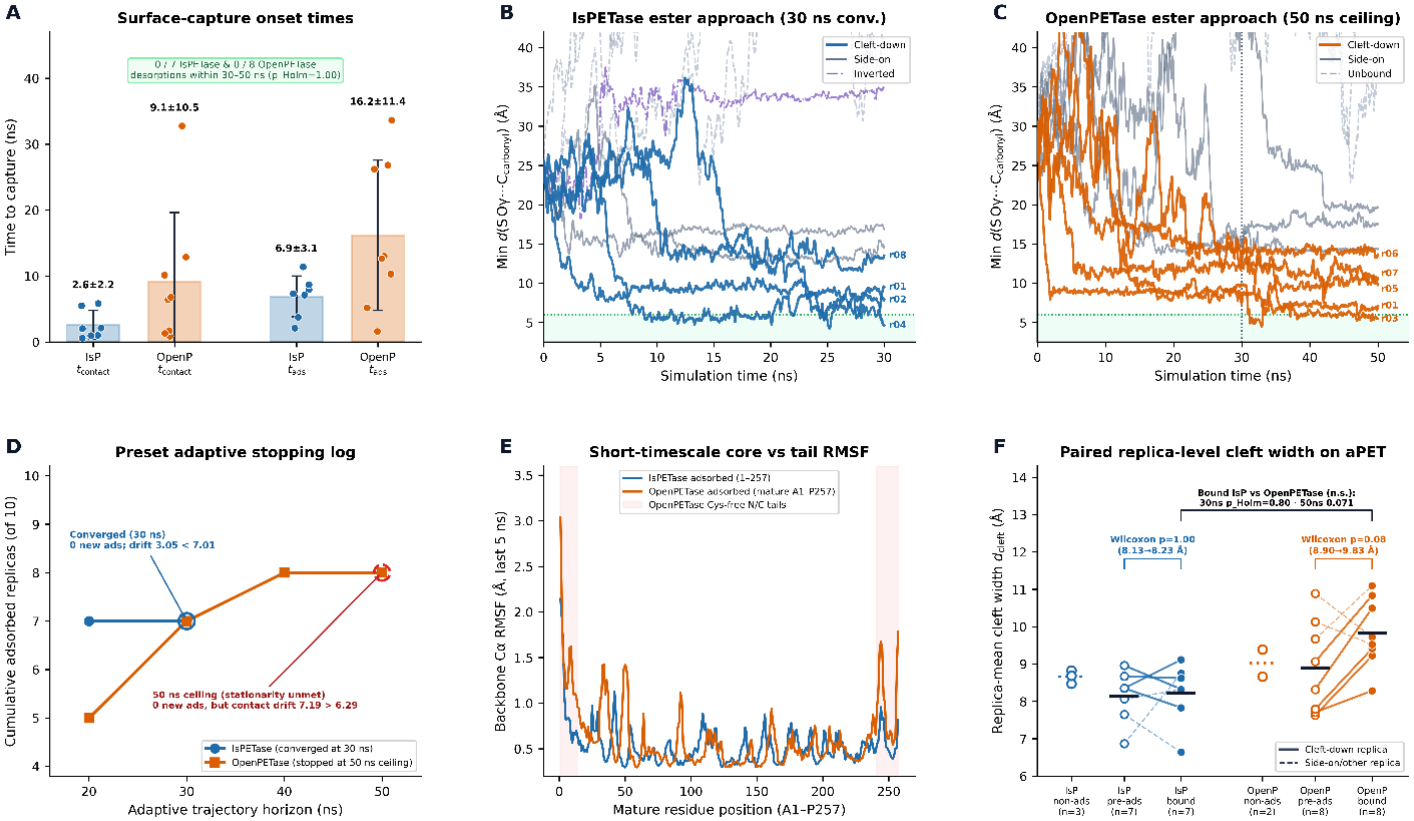
Amorphous PET (aPET) surface molecular dynamics at 323.15 **K.** (**A**) Initial surface contact (*t*_contact_; heavy-atom distance *<* 4.0 Å ) and sustained adsorption onset (*t*_ads_; ≥ 10 contacts maintained for ≥ 1 ns) across adsorbing replicas of *Is*PETase (*n* = 7, blue) and OpenPETase (*n* = 8, orange). Bars represent replica means ± SD with individual values overlaid. No desorption was observed within 30–50 ns. (**B,C**) Per-replica time series (0.3-ns rolling mean) of the minimum distance between catalytic serine O*γ* and surface PET ester carbonyl carbons for (**B**) *Is*PETase (30 ns) and (**C**) OpenPETase (50 ns). The vertical dotted line marks the duration-matched 30-ns checkpoint. Curves distinguish productive cleft-down (cos *θ*_cleft_ *>* 0.5), side-on (−0.3 ≤ cos *θ*_cleft_ ≤ 0.5), inverted (cos *θ*_cleft_ *<* −0.3), and unbound orientations. Green shading indicates the pre-catalytic approach zone (≤ 6.0 Å ). (**D**) Adaptive stopping analysis at 10-ns intervals. *Is*PETase satisfied both convergence criteria at 30 ns, whereas OpenPETase reached the preset 50-ns ceiling without satisfying contact stationarity. (**E**) Backbone C*α* RMSF profiles over the final 5 ns across mature sequence positions A1–P257 for adsorbed replicas of *Is*PETase (*n* = 7) and OpenPETase (*n* = 8). Pink shading indicates the terminal tails (residues 1–14 and 241–257) flanking the *α/β*-hydrolase core. (**F**) Replica-level active-site cleft widths (*d*_cleft_; W185–Y87 in *Is*PETase and W156–F63 in OpenPETase). Paired lines connect pre-adsorption (open circles) and bound-state (filled circles) means within individual adsorbing replicas; non-adsorbed replicas are shown separately. Paired Wilcoxon tests yielded *p* = 1.00 and *p* = 0.078 for *Is*PETase and OpenPETase, respectively. Between-enzyme comparisons used two-sided exact Mann–Whitney *U* tests (*p*_Holm_ = 0.80 at matched 30 ns; *p*_raw_ = 0.0059, *p*_Holm_ = 0.071 at 50 ns). Additional statistics are provided in Table S9.

**Fig. S11:**
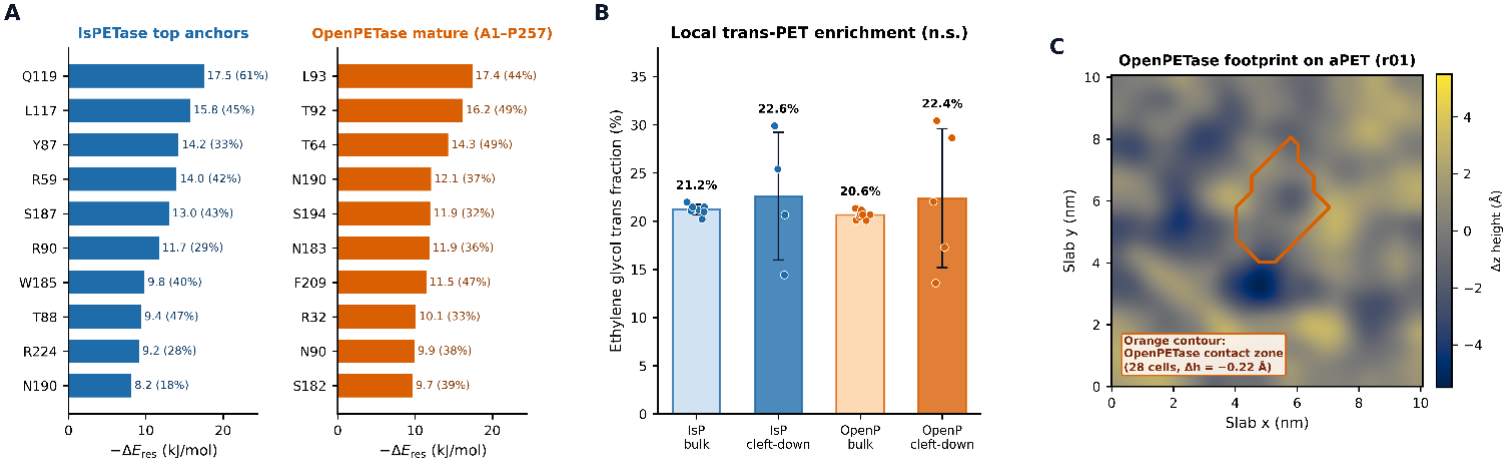
Top mature interfacial PET-binding anchor residues, local polymer dihedral conformation, and surface-topography contact footprint on amorphous PET. (**A**) Top 10 mature interfacial anchor residues of wild-type *Is*PETase (*n* = 7 adsorbed replicas, blue) and OpenPETase (mature positions A1–P257, *n* = 8 adsorbed replicas, orange), ranked by replica-mean bound non-bonded interaction energy, −Δ*E*_res_ = −(Δ*E*_LJ_ + Δ*E*_Coul_) (kJ mol^−1^), calculated using GROMACS energy-group reruns over bound frames in the final 5 ns (101 frames per replica). Values in parentheses indicate mean heavy-atom contact occupancy (*<* 4.0 Å ) in bound frames. Supernumerary template residue N258* is excluded from mature residue rankings and audited separately in Table S11 and Table S12. (**B**) Percentage of amorphous PET ethylene glycol (O–CH_2_–CH_2_–O) dihedrals adopting the extended *trans* conformation (|*ϕ*| *>* 150^◦^) in distal bulk polymer regions (*>* 15 Å from the protein; light bars) compared with the local interfacial contact zone (*<* 5 Å from protein heavy atoms in productive cleft-down replicas; dark bars; IsP, *Is*PETase; OpenP, OpenPETase). For *Is*PETase (*n* = 4), the interfacial and bulk fractions were 22.6 ± 6.6% and 21.2%, respectively; corresponding values for OpenPETase (*n* = 5) were 22.4 ± 7.2% and 20.6% (two-sided Mann–Whitney *U* test, Holm–Bonferroni-adjusted *p*_Holm_ = 1.00). (**C**) Discretized 20×20 lateral surface-elevation map, Δ*z*(*x, y*) (Å ), relative to the mean upper slab plane across the 10.16 × 10.16 nm^2^ periodic amorphous PET slab, averaged over the final 5 ns of OpenPETase replica r01 (a cutoff-isolated trajectory with min *d*[N258^∗^, PET] = 23.6 Å ). The protein heavy-atom contact footprint is outlined by an orange polygon spanning 28 grid cells (mean surface depression Δ*h* = −0.22 Å ).

## Supplementary Tables

**Table S1:** Amino acid sequences of OpenPETase.

| **ID** | **Length (aa)** | **Amino acid sequence** |
|---|---|---|
| OpenPETase | 258 | AANPYERGPAPTTASVDASRGSFATATVTVSRSSVSGFGGGTIYYPTSTSAGTFGAVAISPGFTASQSSISWLGPRLASQGFVVITIDTNSTLDQPDSRGTQLLAALDYLTGSSSVRARVDRTRLAVMGHSMGGGGSLSASRSRPSLKASVPLTPWHTDKTFNTSVPQLIIGAENDTVAPVSNHAIPFYNSIPSTTPKVYLELNNASHFAPNSPNTTIASYSIAWMKRWVDNDSRYTQYLSPGATNSLVSDFQQNSPN |

**Table S2:** Hyperparameters used for PETase-specific fine-tuning of ProGen2-small. Training configuration and optimization parameters used to fine-tune the ProGen2-small model on the curated PETase sequence dataset.

| **Parameter** | **Value** |
|---|---|
| Base model | ProGen2-small (151M parameters) |
| Maximum sequence length | 1024 tokens |
| Training steps | 6,825 |
| Optimizer | Adam |
| Maximum learning rate | 5 × 10<sup>−5</sup> |
| Weight decay | 1 × 10<sup>−4</sup> |
| Learning-rate schedule | Cosine decay |
| Linear warmup steps | 1,000 |
| Batch size | 64 |
| Training precision | BF16 |
| Fine-tuning strategy | Full-parameter |
| Fine-tuning framework | Pytorch Lightning 2.2.0 |

**Table S3:** Perplexity of the fine-tuned ProGen2 model across evaluation datasets. Perplexity was calculated as PPL = *e*^L^.

| **Dataset** | **Perplexity** |
|---|---|
| Training | 1.2743 |
| Validation | 1.2533 |
| Out-of-distribution (OOD) | 1.8944 |

**Table S4:** In silico metrics for the 27 designed PETase candidates. Sequence identity is reported as a percentage against the training set. pLDDT is the mean per-residue confidence of the predicted structure. TM-score was computed between each predicted structure and the crystal structure of wild-type *Is*PETase (PDB: 5XJH).

| Candidate | Sequence identity (%) | pLDDT | TM-score (vs. 5XJH) |
|---|---|---|---|
| B1 | 65.0 | 90.7 | 0.880 |
| B2 | 64.5 | 91.5 | 0.875 |
| B3 | 71.6 | 92.7 | 0.901 |
| B4 | 50.8 | 85.8 | 0.851 |
| B5 | 60.9 | 91.2 | 0.890 |
| B6 | 58.0 | 86.6 | 0.879 |
| B7 | 65.9 | 91.6 | 0.860 |
| OpenPETase | 74.6 | 94.8 | 0.883 |
| B9 | 69.4 | 90.4 | 0.856 |
| B10 | 67.3 | 90.7 | 0.868 |
| B11 | 56.7 | 86.6 | 0.896 |
| B12 | 59.0 | 88.8 | 0.889 |
| B13 | 62.8 | 85.2 | 0.857 |
| B14 | 55.9 | 89.2 | 0.882 |
| B15 | 66.5 | 89.4 | 0.870 |
| B16 | 67.4 | 92.5 | 0.892 |
| B17 | 55.1 | 91.3 | 0.916 |
| B18 | 69.0 | 92.6 | 0.853 |
| B19 | 59.1 | 93.0 | 0.920 |
| B20 | 64.0 | 90.7 | 0.883 |
| B21 | 56.3 | 91.0 | 0.870 |
| B22 | 67.4 | 92.1 | 0.872 |
| B23 | 69.2 | 87.4 | 0.873 |
| B24 | 72.1 | 91.8 | 0.857 |
| B25 | 52.7 | 85.4 | 0.860 |
| B26 | 61.5 | 89.1 | 0.892 |
| B27 | 70.1 | 90.4 | 0.894 |

**Table S5:**
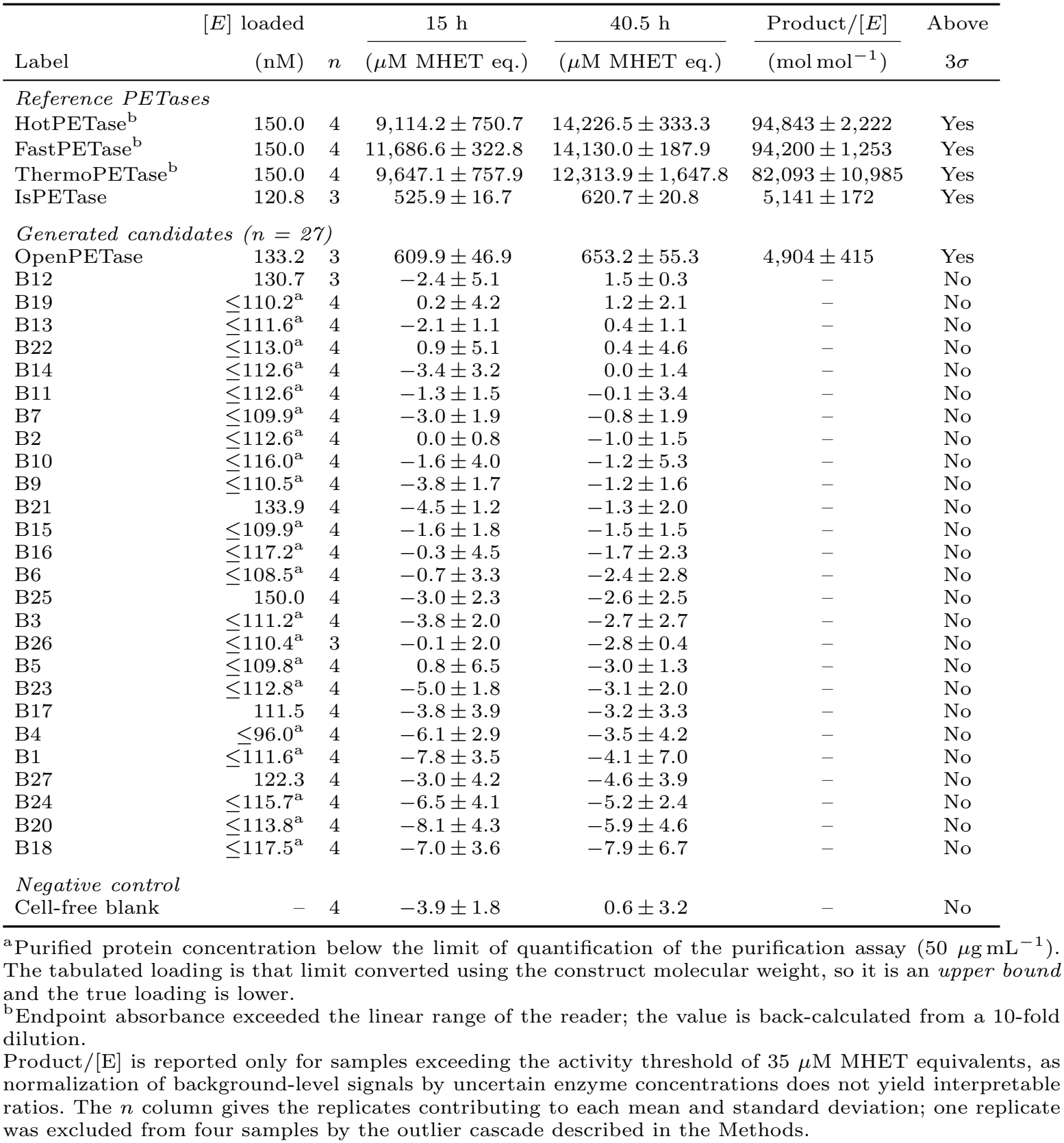
Complete PET depolymerization results for all generated candidates and reference PETases. Purified proteins were incubated with solid PET at 37^◦^C, and aromatic product release was quantified by UV absorbance at 260 nm against a purified MHET standard. Because the assay does not chemically resolve the hydrolysis products, all concentrations are reported as *µ*M MHET equivalents and not as MHET, TPA or BHET. Values are the mean ± standard deviation of the *n* retained replicates at the early (15 h) and final (40.5 h) reads. Product/[*E*] is the endpoint MHET-equivalent product divided by the loaded enzyme concentration, both in *µ*M, and is therefore a dimensionless molar ratio; it is an apparent cumulative quantity referenced to loaded enzyme rather than to titrated active sites, and is not a catalytic constant such as *k*_cat_. The activity threshold is the greater of the mean cell-free blank signal plus three standard deviations (3*σ* = 10.2 *µ*M MHET equivalents, *n* = 4 blank replicates) and the calibration-based limit of quantification (35 *µ*M MHET equivalents). Negative values are analytical fluctuations about background and do not indicate negative hydrolysis; they are reported unchanged rather than truncated at zero.

|  | [*E*] loaded |  | 15 h | 40.5 h | Product/[*E*] | Above |
| Label | (nM) | *n* | (*μ*M MHET eq.) | (*μ*M MHET eq.) | (mol mol<sup>−1</sup>) | 3*σ* |
|---|---|---|---|---|---|---|
| *Reference PETases* |  |  |  |  |  |  |
| HotPETase<sup>b</sup> | 150.0 | 4 | 9,114.2 ± 750.7 | 14,226.5 ± 333.3 | 94,843 ± 2,222 | Yes |
| FastPETase<sup>b</sup> | 150.0 | 4 | 11,686.6 ± 322.8 | 14,130.0 ± 187.9 | 94,200 ± 1,253 | Yes |
| ThermoPETase<sup>b</sup> | 150.0 | 4 | 9,647.1 ± 757.9 | 12,313.9 ± 1,647.8 | 82,093 ± 10,985 | Yes |
| IsPETase | 120.8 | 3 | 525.9 ± 16.7 | 620.7 ± 20.8 | 5,141 ± 172 | Yes |
| *Generated candidates (n = 27)* |  |  |  |  |  |  |
| OpenPETase | 133.2 | 3 | 609.9 ± 46.9 | 653.2 ± 55.3 | 4,904 ± 415 | Yes |
| B12 | 130.7 | 3 | −2.4 ± 5.1 | 1.5 ± 0.3 | – | No |
| B19 | ≤110.2<sup>a</sup> | 4 | 0.2 ± 4.2 | 1.2 ± 2.1 | – | No |
| B13 | ≤111.6<sup>a</sup> | 4 | −2.1 ± 1.1 | 0.4 ± 1.1 | – | No |
| B22 | ≤113.0<sup>a</sup> | 4 | 0.9 ± 5.1 | 0.4 ± 4.6 | – | No |
| B14 | ≤112.6<sup>a</sup> | 4 | −3.4 ± 3.2 | 0.0 ± 1.4 | – | No |
| B11 | ≤112.6<sup>a</sup> | 4 | −1.3 ± 1.5 | −0.1 ± 3.4 | – | No |
| B7 | ≤109.9<sup>a</sup> | 4 | −3.0 ± 1.9 | −0.8 ± 1.9 | – | No |
| B2 | ≤112.6<sup>a</sup> | 4 | 0.0 ± 0.8 | −1.0 ± 1.5 | – | No |
| B10 | ≤116.0<sup>a</sup> | 4 | −1.6 ± 4.0 | −1.2 ± 5.3 | – | No |
| B9 | ≤110.5<sup>a</sup> | 4 | −3.8 ± 1.7 | −1.2 ± 1.6 | – | No |
| B21 | 133.9 | 4 | −4.5 ± 1.2 | −1.3 ± 2.0 | – | No |
| B15 | ≤109.9<sup>a</sup> | 4 | −1.6 ± 1.8 | −1.5 ± 1.5 | – | No |
| B16 | ≤117.2<sup>a</sup> | 4 | −0.3 ± 4.5 | −1.7 ± 2.3 | – | No |
| B6 | ≤108.5<sup>a</sup> | 4 | −0.7 ± 3.3 | −2.4 ± 2.8 | – | No |
| B25 | 150.0 | 4 | −3.0 ± 2.3 | −2.6 ± 2.5 | – | No |
| B3 | ≤111.2<sup>a</sup> | 4 | −3.8 ± 2.0 | −2.7 ± 2.7 | – | No |
| B26 | ≤110.4<sup>a</sup> | 3 | −0.1 ± 2.0 | −2.8 ± 0.4 | – | No |
| B5 | ≤109.8<sup>a</sup> | 4 | 0.8 ± 6.5 | −3.0 ± 1.3 | – | No |
| B23 | ≤112.8<sup>a</sup> | 4 | −5.0 ± 1.8 | −3.1 ± 2.0 | – | No |
| B17 | 111.5 | 4 | −3.8 ± 3.9 | −3.2 ± 3.3 | – | No |
| B4 | ≤96.0<sup>a</sup> | 4 | −6.1 ± 2.9 | −3.5 ± 4.2 | – | No |
| B1 | ≤111.6<sup>a</sup> | 4 | −7.8 ± 3.5 | −4.1 ± 7.0 | – | No |
| B27 | 122.3 | 4 | −3.0 ± 4.2 | −4.6 ± 3.9 | – | No |
| B24 | ≤115.7<sup>a</sup> | 4 | −6.5 ± 4.1 | −5.2 ± 2.4 | – | No |
| B20 | ≤113.8<sup>a</sup> | 4 | −8.1 ± 4.3 | −5.9 ± 4.6 | – | No |
| B18 | ≤117.5<sup>a</sup> | 4 | −7.0 ± 3.6 | −7.9 ± 6.7 | – | No |
| *Negative control* |  |  |  |  |  |  |
| Cell-free blank | – | 4 | −3.9 ± 1.8 | 0.6 ± 3.2 | – | No |

<sup>a</sup>Purified protein concentration below the limit of quantification of the purification assay (50 *μ*g mL<sup>−1</sup>). The tabulated loading is that limit converted using the construct molecular weight, so it is an *upper bound* and the true loading is lower.
<sup>b</sup>Endpoint absorbance exceeded the linear range of the reader; the value is back-calculated from a 10-fold dilution.
Product/[E] is reported only for samples exceeding the activity threshold of 35 *μ*M MHET equivalents, as normalization of background-level signals by uncertain enzyme concentrations does not yield interpretable ratios. The *n* column gives the replicates contributing to each mean and standard deviation; one replicate was excluded from four samples by the outlier cascade described in the Methods.

**Table S6:** Sensitivity analysis of replicate exclusion in PET hydrolysis measurements. To assess the robustness of the comparative PET hydrolysis performance of OpenPETase and IsPETase to replicate exclusion, endpoint measurements at 40.5 h were evaluated both with the original laboratory quality-control exclusions and with all technical replicates retained. Values are reported as mean ± standard deviation. The OpenPETase/IsPETase ratio was calculated from the respective mean values under each replicate inclusion condition. The relative performance of OpenPETase remained consistent regardless of replicate exclusion.

| **PET hydrolysis at 40.5 h** | **QC exclusions applied** | **All replicates included** |
|---|---|---|
| OpenPETase | 653.2 ± 55.3 | 600.8 ± 114.1 |
| IsPETase | 620.7 ± 20.8 | 578.5 ± 86.1 |
| OpenPETase/IsPETase | 1.052 | 1.039 |
| Replicates per enzyme (*n*) | 3 | 4 |

**Table S7:** Conformer- and trajectory-level PET-dimer docking (GNINA) and induced-fit deep-learning co-folding (DynamicBind) summary across 341 receptor conformers (20,277 poses) on wild-type IsPETase and PLM-generated OpenPETase.

| **Enzyme** | **Ensemble<br>× Generator** | **Sampling unit** | *d*<sub>cleft</sub> **(Å)<br>by unit** | **Total poses** | **Competent n<br>& unit rate** | **IsP vs OpenPETase<br>inference** | **Med / min<br>***d***(S⋯C) (Å)** | **Median BD<br>(°)** | **Near-ideal<br>(poses & carriers)** |
|---|---|---|---|---|---|---|---|---|---|
| IsPETase | apo-MD + GNINA | 3 traj (100 medoids) | 8.65 ± 0.64 [8.1/8.5/9.3] | 2,000 | 538 (28.3 ± 7.4% [21.2/27.7/35.9]) | — | 6.50 / 2.88 | 39.5 | 0 (0/100 medoids) |
| IsPETase | BioEmu + GNINA | 52 indep. conformers | 7.76 ± 1.37 | 1,040 | 312 (30.0 ± 27.5%, boot [22.8–37.4]) | — | 5.42 / 3.07 | 44.6 | 2 (1/52 [1.9%] conf.) |
| IsPETase | Reference + GNINA | 1 static structure | 7.67 | 20 | 16 (80.0%, *N* = 1) | — | 3.60 / 3.07 | 60.5 | 0 (0.0% / 0.00%) |
| IsPETase | apo-MD + DynamicBind | 3 traj (100 medoids) | 8.65 ± 0.64 [8.1/8.5/9.3] | 3,950 | 1,944 (49.2 ± 7.5% [45.6/44.1/57.8]) | — | 4.09 / 2.63 | 62.8 | 133 (57/100 medoids) |
| IsPETase | BioEmu + DynamicBind | 52 indep. conformers | 7.76 ± 1.37 | 2,049 | 1,267 (61.8 ± 8.7%, boot [59.4–64.1]) | — | 3.70 / 2.60 | 67.4 | 152 (48/52 [92.3%] conf.) |
| IsPETase | Reference + DynamicBind | 1 static structure | 7.67 | 40 | 14 (35.0%, *N* = 1) | — | 4.78 / 2.77 | 79.1 | 2 (14.3% / 5.00%) |
| IsPETase | All combined (descriptive) | 153 conformers | 8.28 ± 1.60 | 9,099 | 4,091 (45.0% pooled) | — | 4.32 / 2.60 | 59.8 | 289 (7.1% / 3.18%) |
| OpenPETase | apo-MD + GNINA | 3 traj (100 medoids) | 9.49 ± 1.76 [10.2/10.8/7.5] | 2,000 | 349 (18.7 ± 24.2% [6.5/3.0/46.5]) | Descriptive (*N*<sub>traj</sub> = 3) | 6.69 / 2.92 | 41.3 | 0 (0/100 medoids) |
| OpenPETase | BioEmu + GNINA | 87 indep. conformers | 7.75 ± 0.92 | 1,740 | 517 (29.7 ± 25.1%, boot [24.5–35.0]) | Conf. MWU *p*<sub>Holm</sub> = 0.94 | 4.14 / 2.77 | 50.2 | 0 (0/87 [0.0%] conf.) |
| OpenPETase | Reference + GNINA | 1 static structure | 8.44 | 20 | 12 (60.0%, *N* = 1) | Descriptive (*N* = 1) | 3.92 / 3.51 | 35.6 | 0 (0.0% / 0.00%) |
| OpenPETase | apo-MD + DynamicBind | 3 traj (100 medoids) | 9.49 ± 1.76 [10.2/10.8/7.5] | 3,926 | 1,382 (35.6 ± 8.7% [30.6/30.7/45.7]) | Descriptive (*N*<sub>traj</sub> = 3) | 4.66 / 2.67 | 60.9 | 51 (30/100 medoids) |
| OpenPETase | BioEmu + DynamicBind | 87 indep. conformers | 7.75 ± 0.92 | 3,452 | 1,299 (37.6 ± 9.1%, boot [35.8–39.5]) | Conf. MWU *p*<sub>Holm</sub> = 7.96 × 10<sup>−20</sup> | 4.73 / 2.68 | 69.9 | 71 (48/87 [55.2%] conf.) |
| OpenPETase | Reference + DynamicBind | 1 static structure | 8.44 | 40 | 10 (25.0%, *N* = 1) | Descriptive (*N* = 1) | 4.62 / 2.80 | 74.3 | 0 (0.0% / 0.00%) |
| OpenPETase | All combined (descriptive) | 188 conformers | 8.72 ± 1.67 | 11,178 | 3,569 (31.9% pooled) | Descriptive pooled total | 4.95 / 2.67 | 61.3 | 122 (3.4% / 1.09%) |

*Note:* To avoid pose-level pseudoreplication, statistical inference is matched strictly to the independent receptor sampling unit. For BioEmu ensembles (*N* = 52 IsPETase vs 87 OpenPETase independently generated conformers), values report conformer-level mean ± SD competence, 10,000-replicate conformer-cluster bootstrap 95% confidence intervals, and two-sided Mann–Whitney *U* tests across per-conformer competence rates (Holm-adjusted *p*<sub>Holm</sub> across the two BioEmu generator arms). For the BioEmu + DynamicBind analysis, the proportion of conformers carrying at least one near-ideal pose was compared using a two-sided Fisher's exact test (IsPETase, 48/52 [92.3%]; OpenPETase, 48/87 [55.2%]; conditional odds ratio = 9.61, 95% exact CI, 3.11–39.89; *P* = 2.94 × 10<sup>−6</sup>). For apo-MD ensembles (100 medoids extracted from *N*<sub>traj</sub> = 3 independent 300-ns trajectories per enzyme), values report the mean ± SD and [rep 1 / rep 2 / rep 3] means across the 3 independent trajectories descriptively without pose- or medoid-pooled p-values. Static reference structures (*N* = 1) and pooled pose totals are reported descriptively. DynamicBind accounts for 287/289 near-ideal poses in IsPETase (BioEmu + GNINA contributes 2) and 122/122 in OpenPETase (GNINA contributes 0).

**Table S8:**
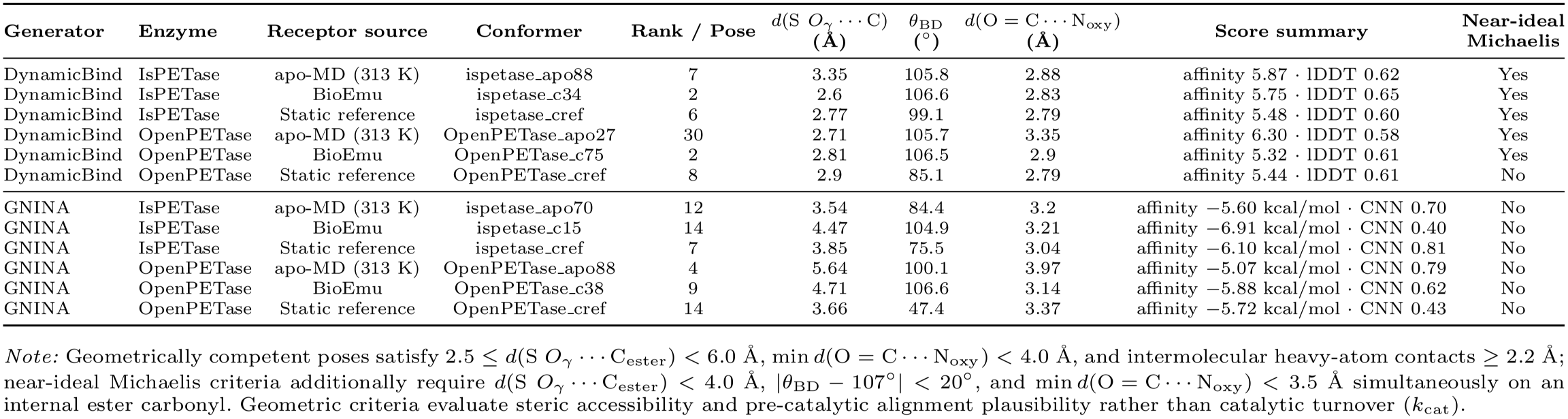
Catalytic-site geometries and scoring metrics of representative top PET-dimer complexes from DynamicBind co-folding and rigid-receptor GNINA docking across all six receptor ensembles.

| **Generator** | **Enzyme** | **Receptor source** | **Conformer** | **Rank / Pose** | *d*(S *O*<sub>*γ*</sub> ··· C)<br>**(Å)** | *θ*<sub>BD</sub><br>**(°)** | *d*(O = C ··· N<sub>oxy</sub>)<br>**(Å)** | **Score summary** | **Near-ideal<br>Michaelis** |
|---|---|---|---|---|---|---|---|---|---|
| DynamicBind | IsPETase | apo-MD (313 K) | ispetase_apo88 | 7 | 3.35 | 105.8 | 2.88 | affinity 5.87 · lDDT 0.62 | Yes |
| DynamicBind | IsPETase | BioEmu | ispetase_c34 | 2 | 2.6 | 106.6 | 2.83 | affinity 5.75 · lDDT 0.65 | Yes |
| DynamicBind | IsPETase | Static reference | ispetase_cref | 6 | 2.77 | 99.1 | 2.79 | affinity 5.48 · lDDT 0.60 | Yes |
| DynamicBind | OpenPETase | apo-MD (313 K) | OpenPETase_apo27 | 30 | 2.71 | 105.7 | 3.35 | affinity 6.30 · lDDT 0.58 | Yes |
| DynamicBind | OpenPETase | BioEmu | OpenPETase_c75 | 2 | 2.81 | 106.5 | 2.9 | affinity 5.32 · lDDT 0.61 | Yes |
| DynamicBind | OpenPETase | Static reference | OpenPETase_cref | 8 | 2.9 | 85.1 | 2.79 | affinity 5.44 · lDDT 0.61 | No |
| GNINA | IsPETase | apo-MD (313 K) | ispetase_apo70 | 12 | 3.54 | 84.4 | 3.2 | affinity −5.60 kcal/mol · CNN 0.70 | No |
| GNINA | IsPETase | BioEmu | ispetase_c15 | 14 | 4.47 | 104.9 | 3.21 | affinity −6.91 kcal/mol · CNN 0.40 | No |
| GNINA | IsPETase | Static reference | ispetase_cref | 7 | 3.85 | 75.5 | 3.04 | affinity −6.10 kcal/mol · CNN 0.81 | No |
| GNINA | OpenPETase | apo-MD (313 K) | OpenPETase_apo88 | 4 | 5.64 | 100.1 | 3.97 | affinity −5.07 kcal/mol · CNN 0.79 | No |
| GNINA | OpenPETase | BioEmu | OpenPETase_c38 | 9 | 4.71 | 106.6 | 3.14 | affinity −5.88 kcal/mol · CNN 0.62 | No |
| GNINA | OpenPETase | Static reference | OpenPETase_cref | 14 | 3.66 | 47.4 | 3.37 | affinity −5.72 kcal/mol · CNN 0.43 | No |

*Note:* Geometrically competent poses satisfy 2.5 ≤ *d*(S *O*<sub>*γ*</sub> ··· C<sub>ester</sub>) < 6.0 Å, min *d*(O = C ··· N<sub>oxy</sub>) < 4.0 Å, and intermolecular heavy-atom contacts ≥ 2.2 Å; near-ideal Michaelis criteria additionally require *d*(S *O*<sub>*γ*</sub> ··· C<sub>ester</sub>) < 4.0 Å, \|*θ*<sub>BD</sub> − 107°\| < 20°, and min *d*(O = C ··· N<sub>oxy</sub>) < 3.5 Å simultaneously on an internal ester carbonyl. Geometric criteria evaluate steric accessibility and pre-catalytic alignment plausibility rather than catalytic turnover (*k*<sub>cat</sub>).

**Table S9:**
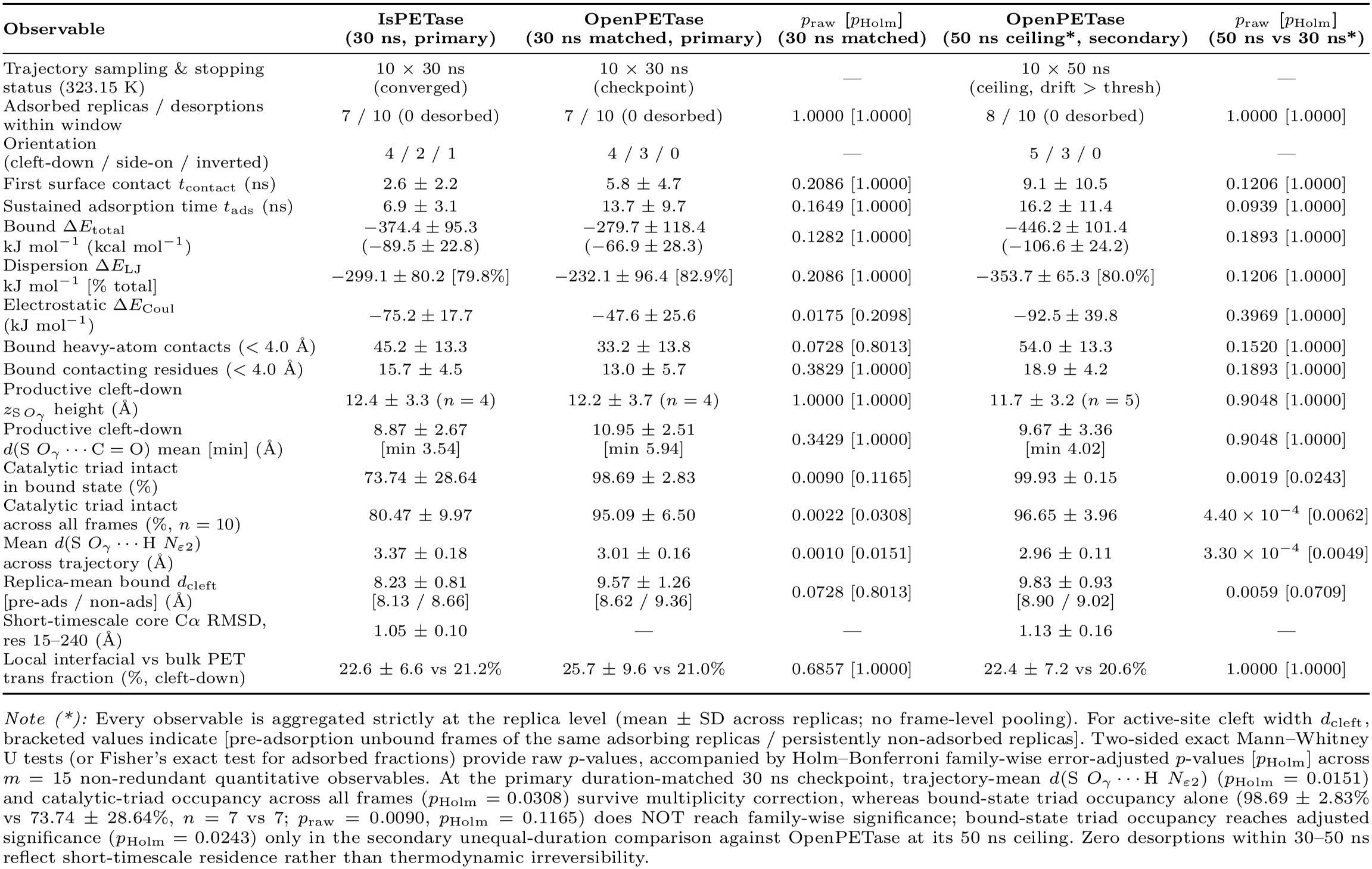
Replica-level all-atom amorphous PET (aPET) surface molecular dynamics observables prioritizing the primary duration-matched 30 ns comparison (10 × 30 ns IsPETase vs 10 × 30 ns OpenPETase) alongside OpenPETase’s secondary 50 ns preset ceiling at 323.15 K.

| **Observable** | **IsPETase<br>(30 ns, primary)** | **OpenPETase<br>(30 ns matched, primary)** | *p*<sub>raw</sub> [*p*<sub>Holm</sub>]<br>**(30 ns matched)** | **OpenPETase<br>(50 ns ceiling\*, secondary)** | *p*<sub>raw</sub> [*p*<sub>Holm</sub>]<br>**(50 ns vs 30 ns\*)** |
|---|---|---|---|---|---|
| Trajectory sampling & stopping<br>status (323.15 K) | 10 × 30 ns<br>(converged) | 10 × 30 ns<br>(checkpoint) | — | 10 × 50 ns<br>(ceiling, drift > thresh) | — |
| Adsorbed replicas / desorptions<br>within window | 7 / 10 (0 desorbed) | 7 / 10 (0 desorbed) | 1.0000 [1.0000] | 8 / 10 (0 desorbed) | 1.0000 [1.0000] |
| Orientation<br>(cleft-down / side-on / inverted) | 4 / 2 / 1 | 4 / 3 / 0 | — | 5 / 3 / 0 | — |
| First surface contact *t*<sub>contact</sub> (ns) | 2.6 ± 2.2 | 5.8 ± 4.7 | 0.2086 [1.0000] | 9.1 ± 10.5 | 0.1206 [1.0000] |
| Sustained adsorption time *t*<sub>ads</sub> (ns) | 6.9 ± 3.1 | 13.7 ± 9.7 | 0.1649 [1.0000] | 16.2 ± 11.4 | 0.0939 [1.0000] |
| Bound Δ*E*<sub>total</sub><br>kJ mol<sup>−1</sup> (kcal mol<sup>−1</sup>) | −374.4 ± 95.3<br>(−89.5 ± 22.8) | −279.7 ± 118.4<br>(−66.9 ± 28.3) | 0.1282 [1.0000] | −446.2 ± 101.4<br>(−106.6 ± 24.2) | 0.1893 [1.0000] |
| Dispersion Δ*E*<sub>LJ</sub><br>kJ mol<sup>−1</sup> [% total] | −299.1 ± 80.2 [79.8%] | −232.1 ± 96.4 [82.9%] | 0.2086 [1.0000] | −353.7 ± 65.3 [80.0%] | 0.1206 [1.0000] |
| Electrostatic Δ*E*<sub>Coul</sub><br>(kJ mol<sup>−1</sup>) | −75.2 ± 17.7 | −47.6 ± 25.6 | 0.0175 [0.2098] | −92.5 ± 39.8 | 0.3969 [1.0000] |
| Bound heavy-atom contacts (< 4.0 Å) | 45.2 ± 13.3 | 33.2 ± 13.8 | 0.0728 [0.8013] | 54.0 ± 13.3 | 0.1520 [1.0000] |
| Bound contacting residues (< 4.0 Å) | 15.7 ± 4.5 | 13.0 ± 5.7 | 0.3829 [1.0000] | 18.9 ± 4.2 | 0.1893 [1.0000] |
| Productive cleft-down<br>*z*<sub>S *O*<sub>γ</sub></sub> height (Å) | 12.4 ± 3.3 (*n* = 4) | 12.2 ± 3.7 (*n* = 4) | 1.0000 [1.0000] | 11.7 ± 3.2 (*n* = 5) | 0.9048 [1.0000] |
| Productive cleft-down<br>*d*(S *O*<sub>γ</sub> ··· C = O) mean [min] (Å) | 8.87 ± 2.67<br>[min 3.54] | 10.95 ± 2.51<br>[min 5.94] | 0.3429 [1.0000] | 9.67 ± 3.36<br>[min 4.02] | 0.9048 [1.0000] |
| Catalytic triad intact<br>in bound state (%) | 73.74 ± 28.64 | 98.69 ± 2.83 | 0.0090 [0.1165] | 99.93 ± 0.15 | 0.0019 [0.0243] |
| Catalytic triad intact<br>across all frames (%, *n* = 10) | 80.47 ± 9.97 | 95.09 ± 6.50 | 0.0022 [0.0308] | 96.65 ± 3.96 | 4.40 × 10<sup>−4</sup> [0.0062] |
| Mean *d*(S *O*<sub>γ</sub> ··· H *N*<sub>ε2</sub>)<br>across trajectory (Å) | 3.37 ± 0.18 | 3.01 ± 0.16 | 0.0010 [0.0151] | 2.96 ± 0.11 | 3.30 × 10<sup>−4</sup> [0.0049] |
| Replica-mean bound *d*<sub>cleft</sub><br>[pre-ads / non-ads] (Å) | 8.23 ± 0.81<br>[8.13 / 8.66] | 9.57 ± 1.26<br>[8.62 / 9.36] | 0.0728 [0.8013] | 9.83 ± 0.93<br>[8.90 / 9.02] | 0.0059 [0.0709] |
| Short-timescale core C*α* RMSD,<br>res 15–240 (Å) | 1.05 ± 0.10 | — | — | 1.13 ± 0.16 | — |
| Local interfacial vs bulk PET<br>trans fraction (%, cleft-down) | 22.6 ± 6.6 vs 21.2% | 25.7 ± 9.6 vs 21.0% | 0.6857 [1.0000] | 22.4 ± 7.2 vs 20.6% | 1.0000 [1.0000] |

*Note (\*):* Every observable is aggregated strictly at the replica level (mean ± SD across replicas; no frame-level pooling). For active-site cleft width *d*<sub>cleft</sub>, bracketed values indicate [pre-adsorption unbound frames of the same adsorbing replicas / persistently non-adsorbed replicas]. Two-sided exact Mann–Whitney U tests (or Fisher's exact test for adsorbed fractions) provide raw *p*-values, accompanied by Holm–Bonferroni family-wise error-adjusted *p*-values [*p*<sub>Holm</sub>] across *m* = 15 non-redundant quantitative observables. At the primary duration-matched 30 ns checkpoint, trajectory-mean *d*(S *O*<sub>γ</sub> ··· H *N*<sub>ε2</sub>) (*p*<sub>Holm</sub> = 0.0151) and catalytic-triad occupancy across all frames (*p*<sub>Holm</sub> = 0.0308) survive multiplicity correction, whereas bound-state triad occupancy alone (98.69 ± 2.83% vs 73.74 ± 28.64%, *n* = 7 vs 7; *p*<sub>raw</sub> = 0.0090, *p*<sub>Holm</sub> = 0.1165) does NOT reach family-wise significance; bound-state triad occupancy reaches adjusted significance (*p*<sub>Holm</sub> = 0.0243) only in the secondary unequal-duration comparison against OpenPETase at its 50 ns ceiling. Zero desorptions within 30–50 ns reflect short-timescale residence rather than thermodynamic irreversibility.

**Table S10:** Per-replica (r01–r10) adsorption kinetics, non-bonded interaction energies, orientation regimes, ester-approach distances, interfacial catalytic-triad retention, and full-trajectory N258*–PET clearance on amorphous PET at 323.15 K.

| **System** | **Replica** | **State** | *t*<sub>contact</sub> **/** *t*<sub>ads</sub><br>**(ns)** | Δ*E*<sub>total</sub><br>**(kJ/mol)** | Δ*E*<sub>LJ</sub> **/** Δ*E*<sub>Coul</sub> | **Contacts**<br>**(atoms / res)** | cos *θ*<sub>cleft</sub> | *z*<sub>Ser</sub><br>**(Å)** | *d*(S ⋯ C = O)<br>**mean / min (Å)** | **Triad intact**<br>**bound / all (%)** | **N258\* min** *d* **30/50 ns (Å)**<br>**[%** < 4 **Å]** |
|---|---|---|---|---|---|---|---|---|---|---|---|
| IsPETase (30 ns conv.) | r01 | Cleft-down (productive) | 2.07 / 7.95 | −351.7 | −289.0 / −62.7 | 42.2 / 13.4 | 0.78 | 13.6 | 6.70 / 3.54 | 96.0 / 84.2 | — |
| IsPETase (30 ns conv.) | r02 | Cleft-down (productive) | 0.60 / 2.12 | −381.1 | −290.7 / −90.4 | 46.2 / 16.6 | 0.91 | 9.3 | 8.71 / 6.51 | 99.8 / 71.4 | — |
| IsPETase (30 ns conv.) | r03 | Unbound | — / — | 0.0 | — | 0 / 0 | — | — | — / 18.1 | — / 85.4 | — |
| IsPETase (30 ns conv.) | r04 | Cleft-down (productive) | 5.52 / 7.34 | −315.2 | −256.4 / −58.8 | 34.2 / 11.9 | 0.97 | 10.1 | 7.41 / 3.72 | 54.1 / 74.4 | — |
| IsPETase (30 ns conv.) | r05 | Inverted (back-on) | 1.03 / 11.43 | −329.0 | −253.0 / −76.0 | 39.5 / 14.5 | −0.85 | 36.1 | 34.15 / 16.92 | 74.9 / 63.5 | — |
| IsPETase (30 ns conv.) | r06 | Side-on | 0.99 / 3.79 | −376.5 | −301.6 / −74.9 | 43.6 / 15.3 | 0.46 | 16.2 | 13.68 / 11.07 | 95.8 / 95.0 | — |
| IsPETase (30 ns conv.) | r07 | Unbound | — / — | 0.0 | — | 0 / 0 | — | — | — / 18.9 | — / 90.9 | — |
| IsPETase (30 ns conv.) | r08 | Cleft-down (productive) | 2.15 / 8.72 | −289.7 | −231.5 / −58.3 | 36.6 / 12.5 | 0.53 | 16.5 | 12.67 / 10.68 | 20.2 / 70.9 | — |
| IsPETase (30 ns conv.) | r09 | Unbound | — / — | 0.0 | — | 0 / 0 | — | — | — / 25.4 | — / 86.5 | — |
| IsPETase (30 ns conv.) | r10 | Side-on | 5.88 / 7.12 | −577.5 | −471.8 / −105.6 | 73.8 / 25.3 | −0.05 | 19.4 | 16.79 / 14.92 | 75.4 / 82.5 | — |
| OpenPETase (50 ns ceiling) | r01 | Cleft-down (productive) | 0.92 / 1.61 | −458.9 | −388.8 / −70.2 | 56.1 / 18.1 | 0.95 | 8.1 | 6.89 / 4.02 | 100.0 / 99.9 | 23.6 / 23.6<br>(0.0% / 0.0%) |
| OpenPETase (50 ns ceiling) | r02 | Unbound | — / — | 0.0 | — | 0 / 0 | — | — | — / 25.8 | — / 96.1 | 26.3 / 26.3<br>(0.0% / 0.0%) |
| OpenPETase (50 ns ceiling) | r03 | Cleft-down (productive) | 12.92 / 26.21 | −302.9 | −259.0 / −43.9 | 38.5 / 14.1 | 0.99 | 9.6 | 5.80 / 4.47 | 100.0 / 93.3 | 14.7 / 14.7<br>(0.0% / 0.0%) |
| OpenPETase (50 ns ceiling) | r04 | Side-on | 32.75 / 33.64 | −475.5 | −371.6 / −103.8 | 62.9 / 22.0 | 0.02 | 22.8 | 19.61 / 17.69 | 100.0 / 99.7 | 10.7 / 2.7<br>(0.0% / 27.1%) |
| OpenPETase (50 ns ceiling) | r05 | Cleft-down (productive) | 6.42 / 13.02 | −400.4 | −324.2 / −76.2 | 49.9 / 19.9 | 0.61 | 12.3 | 10.33 / 5.80 | 99.6 / 87.1 | 26.4 / 26.4<br>(0.0% / 0.0%) |
| OpenPETase (50 ns ceiling) | r06 | Cleft-down (productive) | 6.81 / 10.31 | −325.6 | −265.5 / −60.2 | 37.0 / 12.3 | 0.60 | 16.7 | 14.07 / 12.34 | 100.0 / 98.6 | 3.2 / 2.7<br>(0.7% / 10.8%) |
| OpenPETase (50 ns ceiling) | r07 | Cleft-down (productive) | 1.75 / 5.21 | −467.1 | −371.6 / −95.5 | 47.5 / 18.0 | 0.59 | 11.8 | 11.28 / 7.97 | 99.8 / 97.4 | 31.5 / 29.1<br>(0.0% / 0.0%) |
| OpenPETase (50 ns ceiling) | r08 | Side-on | 1.30 / 26.84 | −607.7 | −437.7 / −170.0 | 74.8 / 22.9 | −0.08 | 21.6 | 17.72 / 12.57 | 100.0 / 96.2 | 3.4 / 2.8<br>(1.0% / 23.9%) |
| OpenPETase (50 ns ceiling) | r09 | Side-on | 10.17 / 12.66 | −531.6 | −411.1 / −120.5 | 65.3 / 24.2 | −0.01 | 21.7 | 14.37 / 12.77 | 100.0 / 99.9 | 13.2 / 11.0<br>(0.0% / 0.0%) |
| OpenPETase (50 ns ceiling) | r10 | Unbound | — / — | 0.0 | — | 0 / 0 | — | — | — / 21.5 | — / 98.2 | 28.9 / 3.3<br>(0.0% / 0.8%) |

*Note:* Bound non-bonded interaction energies and contact counts were averaged over bound frames in the final 5-ns window (101 frames at 50-ps intervals, using GROMACS reruns). For OpenPETase replicas, the rightmost column reports the minimum heavy-atom distance between the supernumerary C-terminal model residue N258\* and the aPET slab across 0–30 ns / 0–50 ns (sampled every 100 ps), followed by the percentage of frames with *d*(N258<sup>\*</sup>, PET) < 4.0 Å. Eight of ten OpenPETase replicas over 0–30 ns (and six of ten over 0–50 ns, including four of five productive cleft-down replicas: r01, r03, r05, r07) remained > 10.6 Å (outside the 1.0 nm GROMACS short-range non-bonded cutoff) throughout.

**Table S11:**
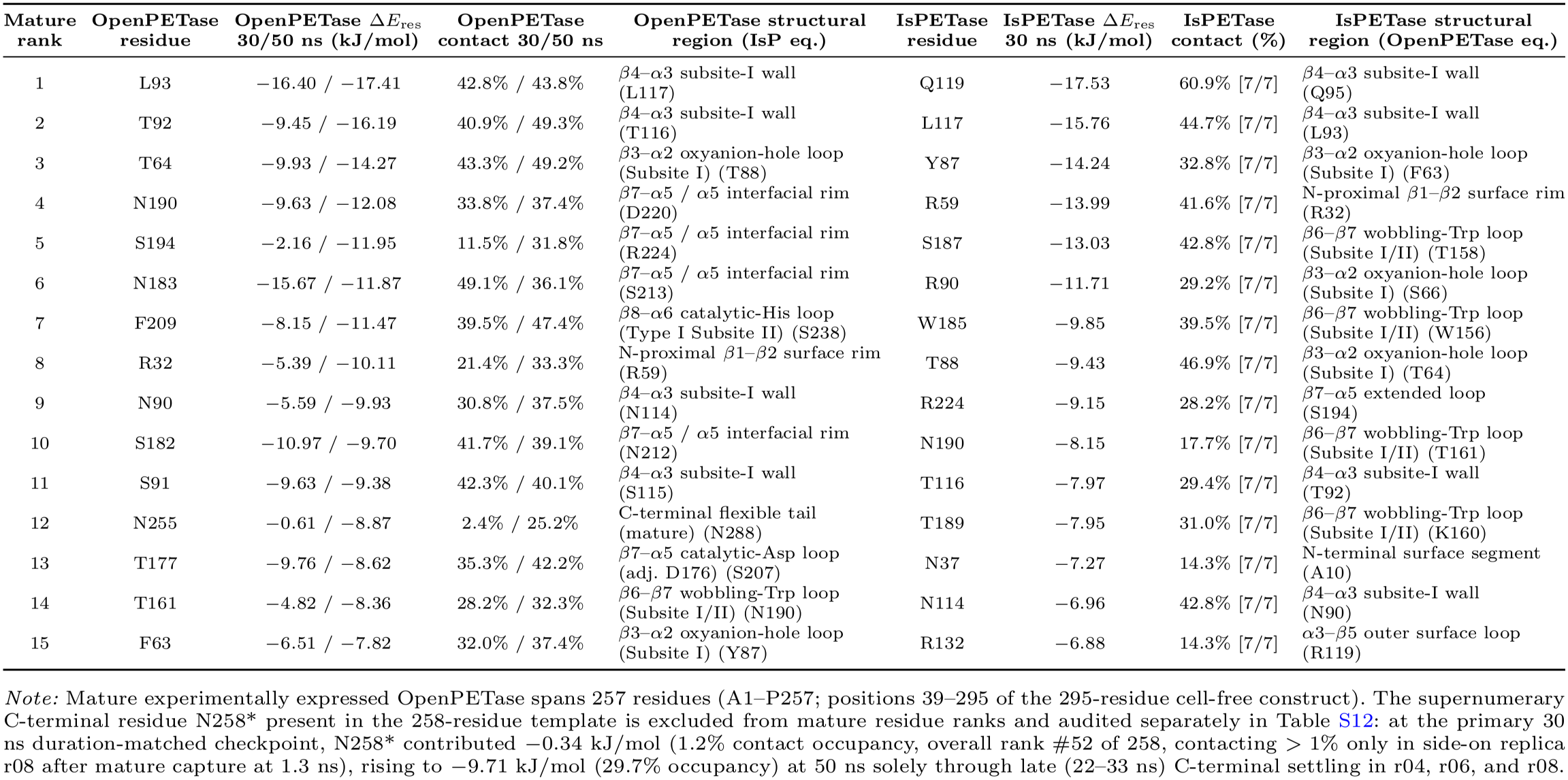
Top 15 mature interfacial PET-binding residues of OpenPETase (positions A1–P257, reported at both the primary 30 ns matched checkpoint and 50 ns ceiling) and wild-type IsPETase (30 ns) ranked by bound per-residue non-bonded interaction energy on amorphous PET.

| **Mature rank** | **OpenPETase residue** | **OpenPETase** Δ*E*<sub>res</sub> **30/50 ns (kJ/mol)** | **OpenPETase contact 30/50 ns** | **OpenPETase structural region (IsP eq.)** | **IsPETase residue** | **IsPETase** Δ*E*<sub>res</sub> **30 ns (kJ/mol)** | **IsPETase contact (%)** | **IsPETase structural region (OpenPETase eq.)** |
|---|---|---|---|---|---|---|---|---|
| 1 | L93 | −16.40 / −17.41 | 42.8% / 43.8% | β4–α3 subsite-I wall (L117) | Q119 | −17.53 | 60.9% [7/7] | β4–α3 subsite-I wall (Q95) |
| 2 | T92 | −9.45 / −16.19 | 40.9% / 49.3% | β4–α3 subsite-I wall (T116) | L117 | −15.76 | 44.7% [7/7] | β4–α3 subsite-I wall (L93) |
| 3 | T64 | −9.93 / −14.27 | 43.3% / 49.2% | β3–α2 oxyanion-hole loop (Subsite I) (T88) | Y87 | −14.24 | 32.8% [7/7] | β3–α2 oxyanion-hole loop (Subsite I) (F63) |
| 4 | N190 | −9.63 / −12.08 | 33.8% / 37.4% | β7–α5 / α5 interfacial rim (D220) | R59 | −13.99 | 41.6% [7/7] | N-proximal β1–β2 surface rim (R32) |
| 5 | S194 | −2.16 / −11.95 | 11.5% / 31.8% | β7–α5 / α5 interfacial rim (R224) | S187 | −13.03 | 42.8% [7/7] | β6–β7 wobbling-Trp loop (Subsite I/II) (T158) |
| 6 | N183 | −15.67 / −11.87 | 49.1% / 36.1% | β7–α5 / α5 interfacial rim (S213) | R90 | −11.71 | 29.2% [7/7] | β3–α2 oxyanion-hole loop (Subsite I) (S66) |
| 7 | F209 | −8.15 / −11.47 | 39.5% / 47.4% | β8–α6 catalytic-His loop (Type I Subsite II) (S238) | W185 | −9.85 | 39.5% [7/7] | β6–β7 wobbling-Trp loop (Subsite I/II) (W156) |
| 8 | R32 | −5.39 / −10.11 | 21.4% / 33.3% | N-proximal β1–β2 surface rim (R59) | T88 | −9.43 | 46.9% [7/7] | β3–α2 oxyanion-hole loop (Subsite I) (T64) |
| 9 | N90 | −5.59 / −9.93 | 30.8% / 37.5% | β4–α3 subsite-I wall (N114) | R224 | −9.15 | 28.2% [7/7] | β7–α5 extended loop (S194) |
| 10 | S182 | −10.97 / −9.70 | 41.7% / 39.1% | β7–α5 / α5 interfacial rim (N212) | N190 | −8.15 | 17.7% [7/7] | β6–β7 wobbling-Trp loop (Subsite I/II) (T161) |
| 11 | S91 | −9.63 / −9.38 | 42.3% / 40.1% | β4–α3 subsite-I wall (S115) | T116 | −7.97 | 29.4% [7/7] | β4–α3 subsite-I wall (T92) |
| 12 | N255 | −0.61 / −8.87 | 2.4% / 25.2% | C-terminal flexible tail (mature) (N288) | T189 | −7.95 | 31.0% [7/7] | β6–β7 wobbling-Trp loop (Subsite I/II) (K160) |
| 13 | T177 | −9.76 / −8.62 | 35.3% / 42.2% | β7–α5 catalytic-Asp loop (adj. D176) (S207) | N37 | −7.27 | 14.3% [7/7] | N-terminal surface segment (A10) |
| 14 | T161 | −4.82 / −8.36 | 28.2% / 32.3% | β6–β7 wobbling-Trp loop (Subsite I/II) (N190) | N114 | −6.96 | 42.8% [7/7] | β4–α3 subsite-I wall (N90) |
| 15 | F63 | −6.51 / −7.82 | 32.0% / 37.4% | β3–α2 oxyanion-hole loop (Subsite I) (Y87) | R132 | −6.88 | 14.3% [7/7] | α3–β5 outer surface loop (R119) |

*Note:* Mature experimentally expressed OpenPETase spans 257 residues (A1–P257; positions 39–295 of the 295-residue cell-free construct). The supernumerary C-terminal residue N258\* present in the 258-residue template is excluded from mature residue ranks and audited separately in Table S12: at the primary 30 ns duration-matched checkpoint, N258\* contributed −0.34 kJ/mol (1.2% contact occupancy, overall rank #52 of 258, contacting > 1% only in side-on replica r08 after mature capture at 1.3 ns), rising to −9.71 kJ/mol (29.7% occupancy) at 50 ns solely through late (22–33 ns) C-terminal settling in r04, r06, and r08.

**Table S12:**
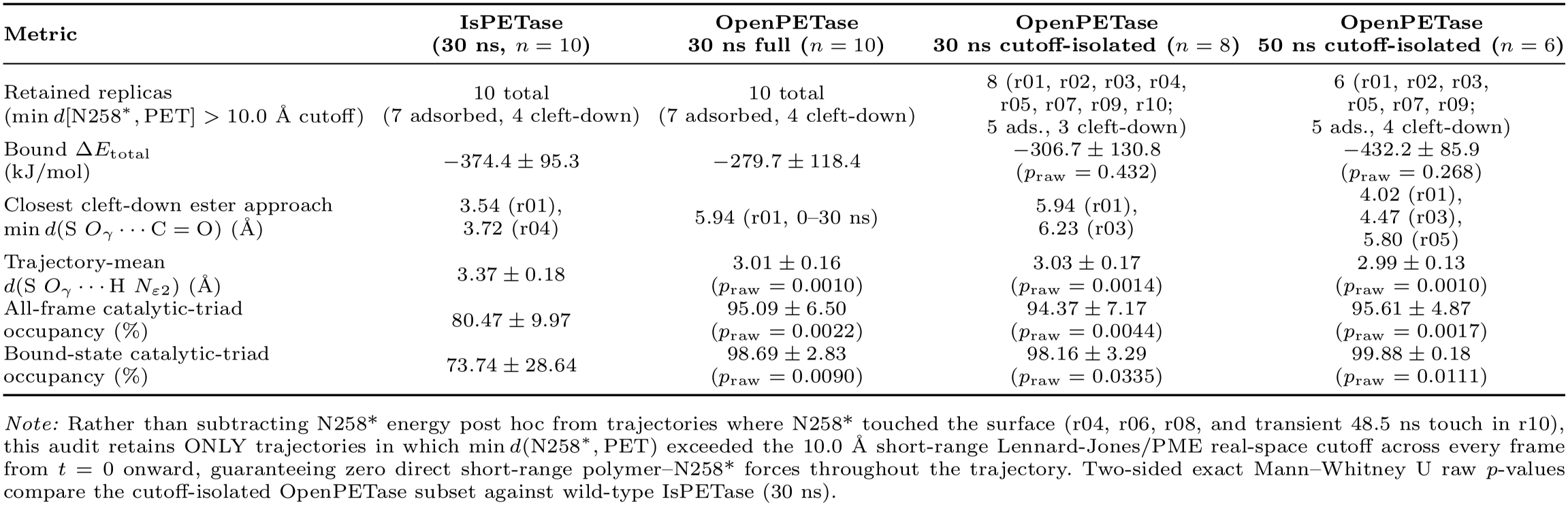
Trajectory-level sensitivity audit restricting OpenPETase strictly to replicas in which supernumerary C-terminal N258* never entered the 1.0 nm (10.0 Å ) GROMACS non-bonded cutoff of the aPET slab at any trajectory frame.

| **Metric** | **IsPETase**<br>**(30 ns,** *n* = 10**)** | **OpenPETase**<br>**30 ns full (***n* = 10**)** | **OpenPETase**<br>**30 ns cutoff-isolated (***n* = 8**)** | **OpenPETase**<br>**50 ns cutoff-isolated (***n* = 6**)** |
|---|---|---|---|---|
| Retained replicas<br>(min *d*[N258<sup>\*</sup>, PET] > 10.0 Å cutoff) | 10 total<br>(7 adsorbed, 4 cleft-down) | 10 total<br>(7 adsorbed, 4 cleft-down) | 8 (r01, r02, r03, r04,<br>r05, r07, r09, r10;<br>5 ads., 3 cleft-down) | 6 (r01, r02, r03,<br>r05, r07, r09;<br>5 ads., 4 cleft-down) |
| Bound Δ*E*<sub>total</sub><br>(kJ/mol) | −374.4 ± 95.3 | −279.7 ± 118.4 | −306.7 ± 130.8<br>(*p*<sub>raw</sub> = 0.432) | −432.2 ± 85.9<br>(*p*<sub>raw</sub> = 0.268) |
| Closest cleft-down ester approach<br>min *d*(S *O*<sub>γ</sub> ⋯ C = O) (Å) | 3.54 (r01),<br>3.72 (r04) | 5.94 (r01, 0–30 ns) | 5.94 (r01),<br>6.23 (r03) | 4.02 (r01),<br>4.47 (r03),<br>5.80 (r05) |
| Trajectory-mean<br>*d*(S *O*<sub>γ</sub> ⋯ H *N*<sub>ε2</sub>) (Å) | 3.37 ± 0.18 | 3.01 ± 0.16<br>(*p*<sub>raw</sub> = 0.0010) | 3.03 ± 0.17<br>(*p*<sub>raw</sub> = 0.0014) | 2.99 ± 0.13<br>(*p*<sub>raw</sub> = 0.0010) |
| All-frame catalytic-triad<br>occupancy (%) | 80.47 ± 9.97 | 95.09 ± 6.50<br>(*p*<sub>raw</sub> = 0.0022) | 94.37 ± 7.17<br>(*p*<sub>raw</sub> = 0.0044) | 95.61 ± 4.87<br>(*p*<sub>raw</sub> = 0.0017) |
| Bound-state catalytic-triad<br>occupancy (%) | 73.74 ± 28.64 | 98.69 ± 2.83<br>(*p*<sub>raw</sub> = 0.0090) | 98.16 ± 3.29<br>(*p*<sub>raw</sub> = 0.0335) | 99.88 ± 0.18<br>(*p*<sub>raw</sub> = 0.0111) |

*Note:* Rather than subtracting N258\* energy post hoc from trajectories where N258\* touched the surface (r04, r06, r08, and transient 48.5 ns touch in r10), this audit retains ONLY trajectories in which min *d*(N258<sup>\*</sup>, PET) exceeded the 10.0 Å short-range Lennard-Jones/PME real-space cutoff across every frame from *t* = 0 onward, guaranteeing zero direct short-range polymer–N258\* forces throughout the trajectory. Two-sided exact Mann–Whitney U raw *p*-values compare the cutoff-isolated OpenPETase subset against wild-type IsPETase (30 ns).

## 5 Supplementary Data

**Supplementary Data 1.** Amino acid sequences of the 27 PLM-generated PETase candidates and reference sequences.

**Supplementary Data 2.** Amino acid sequence of OpenPETase containing the N-terminal hexahistidine-S-tag.

